# Modeling Barrett’s metaplasia in human pluripotent stem cell-derived epithelial-mesenchymal esophageal rafts

**DOI:** 10.64898/2026.12.03.771112

**Authors:** Vered Shacham-Silverberg, Daniel O Kechele, Bailey A T Weatherbee, Justin Groskopf, Karen J Dunber, Mansa Krishnamurthy, Anil K Rustgi, Aaron M Zorn, James M Wells

## Abstract

Diseases impacting the esophagus range from congenital malformations to environmentally driven disorders like Barrett’s esophagus (BE), yet human model systems lack the cellular complexity required to study development and disease mechanisms. Here, we established human esophageal organotypic rafts (HEORs) compromising both epithelium and mesenchyme derived from human pluripotent stem cells (PSC). HEORs generate a multilayered stratified epithelium supported by diverse mesenchymal populations, including fiborblasts and smooth muscle cells, and closely benchmark to the human fetal esophagus histologically and at the single cell level. We modeled metaplasia using an induced PSC line derived from a patient with genetically driven metaplasia. We further modeled reflux-associated disease, we chronically exposed HEORs to bile acids, inducing metaplastic transformation of the epithelium, starting with dedifferentiation, then conversion to a mix of gastric and intestinal epithelium, the hallmark of Barrett’s metaplasia. Together, HEORs provide a scalable, human platform for investigating esophageal development and disease pathogenecies.

## Introduction

The esophagus serves as a conduit for food passage from the pharynx to the stomach. It comprises an inner layer of a stratified squamous epithelium enveloped by layers of mesenchyme and muscle (striated and smooth), and is innervated by the enteric nervous system (ENS) to facilitate peristalsis, propelling food in a unidirectional manner ^1,2^. During development, the esophagus epithelium arises from endoderm-derived dorsal-anterior foregut, while the mesenchyme originates from splanchnic mesoderm and the ENS develop from migrating neural crest cells. Each layer contributes to esophageal function and maintenance and is implicated in various esophageal diseases ^2–5^. Animal models have been pivotal in studying esophagus development and related pathologies ^6–12^. In humans, the squamous-columnar junction is solely at the gastroesophageal junction, the main site of esophageal disease like Barrett’s esophagus (BE) ^12–14^, a chronic condition, affecting approximately 5.5% of U.S. adults, that predominantly impacts the distal esophagus ^15^.

BE in humans is caused by chronic gastric reflux of acids and bile salts, resulting in sustained injury and inflammation. Over time, this yields metaplastic changes in the esophageal epithelium, with loss of the squamous epithelium and the formation of an incomplete intestinal columnar epithelium expressing both gastric (CLDN18, MUC6, MUC5AC) and intestinal (MUC2, CDX2, CDH17) lineage markers. BE is a major risk factor in developing esophagus adenocarcinoma (EAC). EAC is increasing in prevalence and 5-year survival rates are less than 20% ^15–18^. There are several proposed models to explain the cellular origin of BE, including direct conversion of esophageal cells into columnar cells ^19,20^, transformation of cells in the esophageal submucosal gland ^8,21,22^, and migration of gastric cells from the stomach into the esophagus ^11^.

During formation of BE, epithelial-mesenchyme crosstalk driven by the hedgehog pathway is necessary to promote a columnar cell phenotype ^23,24^. Moreover, there are molecular changes in the fibroblasts of BE patients that might affect disease progression and tumorigenesis ^25^. In Eosinophilic Esophagitis (EoE), epithelial cells and fibroblasts communicate to drive changes that were tied to fibrosis which leads to epithelial-to-mesenchymal transition (EMT) ^26,27^. All together these data demonstrate the importance of mesenchyme to accurately model development and diseases of the human esophagus.

Due to substantial differences in the physiology and architecture of the upper GI, the mouse is limited as a model of human gastroesophageal disease. For example, the squamous-columnar junction in the mouse is found in the proximal stomach, due to the existence of the squamous-lined forestomach, which is absent in human ^28^. Because of this, mice require a surgical resection of the forestomach to generate a BE-like phenotype, or CDX2 misexpression in the esophagus ^29,30^. Further, mice lack sub-mucosal glands, that were suggested as the source of metaplasia in BE ^12,19,31^. The use of human-derived tissues bridges this gap and presents opportunities to complement animal studies while addressing human-specific aspects of esophageal biology ^2,32–34^. Existing human models include esophagus epithelial cell lines, which are transformed, or primary culture from patients, which are epithelium only and have limited expansion capacity and require fibroblast addition to support the epithelium ^35,36^. Human embryonic stem cells (hESCs) and pluripotent stem cells (PSCs)-derived esophageal organoids (HEOs) form a stratified epithelium with basal progenitors and well-organized, differentiated layers of epithelium, have proven effective models to study developmental regulators like SOX2, NOTCH, and YAP, as previously reported ^30,37–39^. However, existing human esophageal cultures lack esophageal mesenchyme, which as described above is known to have an important role during esophagus development and disease.

Herein, we describe a new human esophageal organotypic raft (HEOR) culture containing the esophageal epithelium and the mesenchyme derived from iPSCs. This method involves co-differentiation of the epithelium and the mesenchyme, which is faster and more scalable than previous approaches ^40^. HEOR tissues closely resemble the human esophagus, with a stratified epithelium and mesenchymal cells such as fibroblasts and smooth muscle. HEOR epithelium was transcriptionally and histologically benchmarked to human fetal and adult esophageal atlases, demonstrating the presence of basal progenitors and layers of a differentiated epithelium. HEORs also contained a population of cells with a signature similar to sub-mucosal gland-like cells, which were not previously reported in any *in vitro* models. We then used HEORs to model a congenital form of esophageal metaplasia observed in a patient with compound heterozygous mutations in the transcription factor Regulatory factor X6 (RFX6). Last, we used an experimental model of gastric reflux, low pH solution containing bile acids, to identify molecular pathways associated with formation of gastrointestinal metaplasia in HEORs. In the first week of treatment, we observed a down-regulation of stratified squamous epithelial markers, whereas in weeks 2 and 3 we observed induction of gastric and intestinal markers, including the formation of columnar epithelium with gastric, intestinal and mixed phenotypes. In summary, HEORs represent a new complex and scalable platform to study human esophageal development, differentiation and formation of Barrett’s esophagus.

## Results

### Expanding co-developing mesenchyme in PSC-derived human foregut and esophageal monolayer cultures

Pluripotent stem cell (PSC)-derived esophageal organoids (HEOs) ^37,38^ have proven highly useful for studies of esophageal epithelium. However they have several limitations. First, unlike human intestinal and colonic organoids (HIOs and HCOs, respectively) that contain both the epithelium and the mesenchyme ^41,42^, HEOs are largely epithelium and this limits more physiological studies of development and disease. Second, there is no easy experimental access to the HEO lumen, making injury models challenging. Third, HEOs are small and have limited expansion capacity.

We first focused on developing an esophageal model that contained mesenchyme. The mesenchyme in HIOs and HCOs derives from co-developing mesoderm that is present in monolayer cultures at early stages of differentiation. We therefore investigated if we could coax co-development of esophageal mesenchyme to generate more complex esophageal tissues from PSCs. Analysis of definitive endoderm (DE) and anterior foregut (AFG) stages of HEO monolayer cultures identified that DE cultures (day 3) contained 2-5% mesoderm expressing Brachyury/T/TBXT (Figure S1C), which increased to 5% by the AFG stage (day 6) as measured by expression of the mesenchyme progenitor marker FOXF1 (Figure S1C). In the previously published HEO protocol ^37,38^, at day 6, floating spheroids were collected for outgrowth in matrigel, while the remaining monolayers containing mesenchyme were discarded ^37,38^. Herein, we focused on monolayers containing mesenchyme to determine if extending culture would allow expansion of co-differentiating mesenchyme cells along with the epithelium. Analysis of monolayers between days 9-13 indicated that the FOXF1+ mesenchyme population expands up to 5-10% of total cell population, with the majority (>80%) remaining FOXA2-positive endodermal epithelium (Figures S1B-C). At day 9, over 70% of the cells expressed SOX2 and this expanded to 80% by day 13 (Figure S1D). The esophageal progenitor marker TP63, was expressed at low levels (<1%) at day 9, but increased to over 5% by day 13.

We next explored experimental conditions that would allow for expansion of both mesenchymal and epithelial cells in day 9 or 13 monolayers (Figure S2A). Either day 9 monolayers (Figure S2A top) or day 13 monolayers (Figure S2A bottom) were dissociated and placed on Collagen IV-coated plates, a condition known to favor growth of mesenchyme derivatives with media that supports growth of squamous epithelial cells (Keratinocytes-SFM media). The FOXF1-population of mesenchyme from day 9 monolayer cultures expanded after 5 days on the Collagen IV-coated plates (Figures S2A top, S2B-S2C) in contrast to cells maintained on Matrigel-coated plates (Day 13, Figure S2A bottom, S2C). An increase in FOXF1+ mesenchyme progenitors was observed when day 13 monolayer was cultured on the Collagen IV-coated plates (Figure S2A bottom and data not shown). These cultures maintained the expression of esophageal epithelial markers SOX2 and TP63, with TP63 showing a robust and significant increase in expression (Figure S2D). This supports the premise that Collagen IV coating and keratinocyte media allow for expansion of both esophageal epithelial cells and mesenchymal cells.

### Generation and characterization of human esophageal organotypic rafts (HEORs) with epithelial and mesenchymal compartments

We next determined which of the expanded monolayers above could be used to generate human esophageal organotypic raft cultures with mesechyme (HEORs), which would allow for easy luminal access. Day 9 or Day 13 cultures, which were expanded on Collagen IV (days 14 and 18 respectively), were dissociated and cultured on Collagen IV-coated transwells to initiate esophageal raft cultures under air-liquid-interface (ALI) conditions (Figures S2A, S3). During the initial 5 days in the transwells, cells (top compartment) were treated with dual SMAD inhibition (A-83-1 and DMH-1) to stimulate basal layer proliferation (Figure S3B), as demonstrated previously^43^, along with ROCK inhibitor to enhance cell survival. Subsequently, the cultures were transitioned to ALI conditions to induce differentiation and stratification of the esophageal epithelium. After 4 weeks at ALI, a robust layer of cells was observed on the membrane (Figure S3B, day 47), indicative of successful 3D tissue formation. The gross morphology of cultures treated with dual SMAD inhibition was thicker and more uniform than ones without inhibition (Figure S3B). Histological and immunostaining of HEORs from day 9 or day 13 monolayers demonstrated day 9 monolayers gave rise to well-organized, esophageal raft cultures comprising both a stratified epithelium and mesenchyme, whereas day 13-derived cultured lacked essential esophageal markers (eg. TP63) (Figure S2E, Figure 1). Therefore, all subsequent studies were done with HEORs derived from expanded day 9 monolayers (Figures 1A and 1B).

**Figure 1:**
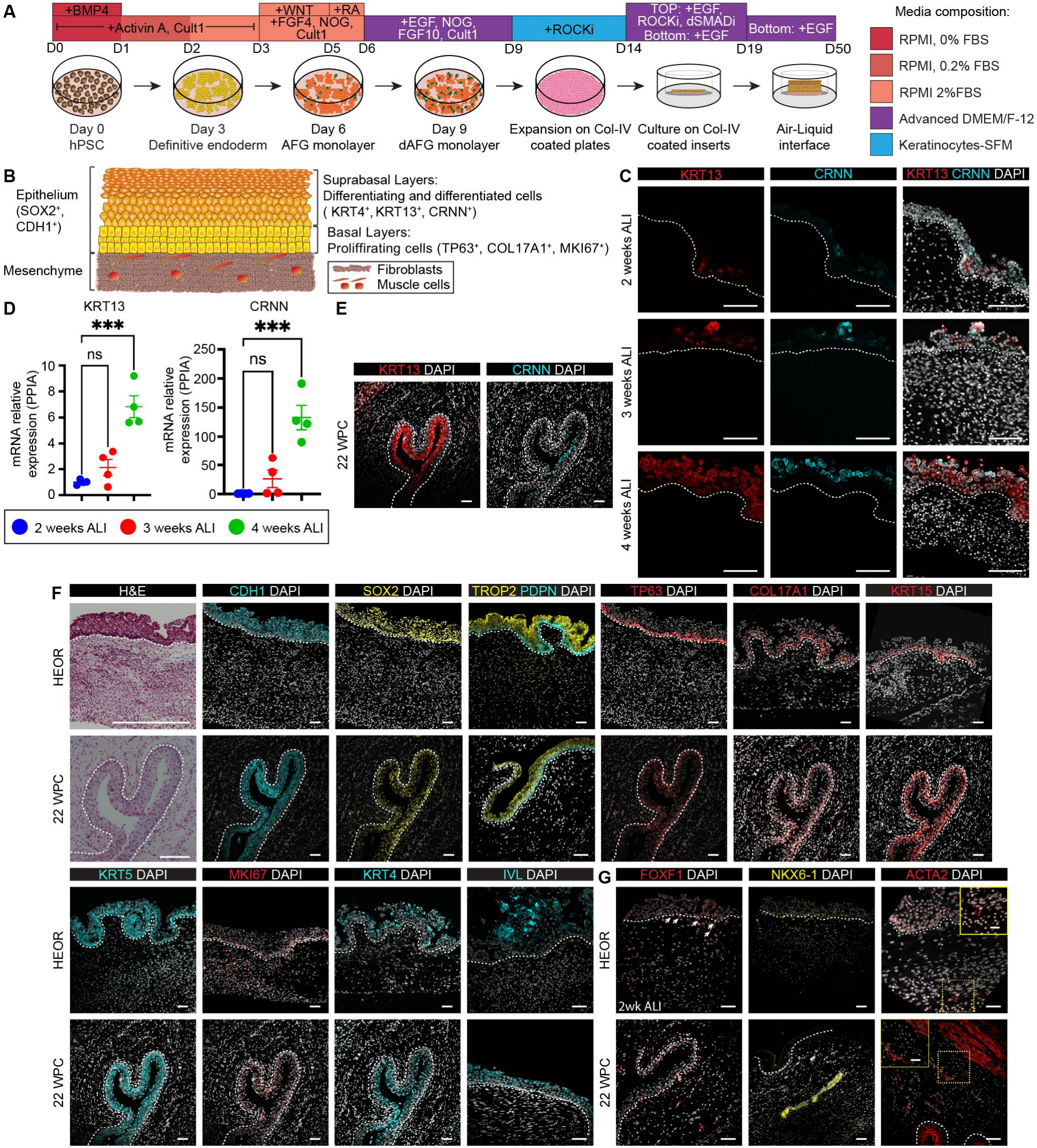
Development of hPSC-derived human esophageal raft cultures consisting of both epithelium and mesenchyme. **A.** Protocol for the co-differentiation of hESC into human esophageal organotypic raft (HEOR) cultures consisting of human esophagus epithelium and mesenchyme. **B.** Schematic of cross-section through HEOR. **C.** immunofluorescence (IF) of HEOR after 2, 3 and 4 weeks of air-liquid interface (ALI) of late differentiation markers (KRT13, CRNN). **D.** Relative transcripts expression (normalized to PPIA) of KRT13 and CRNN over HEOR after 2, 3 and 4 weeks of ALI. **E.** Representative IF images of late-differentiation markers, KRT13 and CRNN, in human fetal esophagus sections at 22 weeks post conception (WPC). **F.** Representative H&E and IF images of both HEOR (top) and human fetal esophagus at 22WPC (bottom). Sections labeled with pan-epithelial marker E-cadherin (CDH1), pan esophageal markers (SOX2, TROP2), basal layer markers (PDPN, TP63, COL17A1, KRT15, KRT5), cell proliferation marker (MKI67) and suprabasal differentiated cells marker (KRT4, IVL) **G.** Representative IF images of mesenchyme progenitors (FOXF1), esophagus mesenchyme (NKX6-1), and smooth muscle (ACTA2) markers in HEOR (top) and human fetal esophagus at 22WPC (bottom). In H&E and IF images white dashed line marks epithelium and mesenchyme border. All HEOR images are at 4 weeks ALI, unless stated otherwise (FOXF1-2WK ALI). Inset in G (ACTA2) shows higher magnification views of the boxed area. Scale bars: C-100μm, E-50μm, F-H&E 100μm, IF 50μm, G-50μm, ACTA2 inset-25μm. Data at D are presented as mean ± SEM, statistical significance was assessed by one-way ANOVA, ns-nonsignificant, ***P<0.001, N=6.

### Morphologic comparison of human esophageal raft cultures to human fetal esophagus

The developing human esophagus becomes organized into a stratified squamous epithelium between 16-20 weeks of gestation. At these stages, the adjacent mesenchyme contains populations of fibroblasts and smooth muscle cells (Figure 1B). We performed histologic and RNA-based analysis of HEOR cultures at three time-points during ALI differentiation (2, 3 and 4 weeks in ALI). We observed progressive formation of progenitor and terminal differentiated layers of the epithelium, both by immunofluorescence staining and gene expression (Figures 1C-1D, S4A). After 4 weeks in ALI, HEORs expressed markers of the different stratified layers found in esophageal epithelium (SOX2, TROP2/TACSTD2, PDPN, TP63, COL17A1, KRT15, KRT5, KRT4, KRT14, IVL, MUC22) (Figures 1F, S4A). Given their fetal nature, we compared HEOR-derived tissues to archived, human fetal esophageal samples from approximately 22 weeks gestation (Figures 1E and 1F). H&E staining of HOERs shows a stratified epithelium adjacent to a multilayered population of presumptive mesenchyme as is found in developing human esophagus (Figure 1F). Using markers expressed in different layers of the stratified epithelium confirmed that HEOR were comparable to human fetal esophagus. For example, both expressed PDPN, TP63, COL17A1, KRT15 and KRT5 in the basal most layers adjacent to the epithelium-mesenchyme border. Additionally, most proliferating cells, as indicated by MKi67 positivity, were confined to the basal layer (Figure 1F). Suprabasal differentiation markers such as KRT13, CRNN, KRT4 and IVL, were also observed (Figure 1C, 1E and 1F). The localization of these markers to basal and suprabasal compartments confirms formation of a stratified epithelium.

To identify markers of developing human esophageal mesenchyme, we used several published single-cell RNA-seq atlases of developing esophagus, focusing on mesenchymal sub-clusters ^5,44–46^. We identified markers of mesenchyme progenitors (FOXF1, lost after 2 weeks ALI), esophageal mesenchyme (e.g., NKX6-1), general mesenchyme and fibroblasts (e.g., Vimentin), myofibroblasts (Smooth muscle actin) as well as more differentiated cell types like smooth muscle (Desmin and Smooth muscle actin) (Figures 1G and S4B). To validate the presences of mesenchyme in HEORs, we compared them to previously published raft cultures lacking mesenchyme ^37,38^, and identified that HEORs had robust expression of esophageal mesenchyme markers in contrast to the HEO-derived rafts lacking mesenchyme (Figure S4C).

In addition to being easily scalable, HEOR cultures were reproducible with an 80% success rate when differentiated from hESC (N=6). Successful differentiation was determined by the presence of HEOR tissues containing stratified esophageal epithelium and mesenchyme and expressing markers described above. Failure to differentiate at any stage of the protocol, or the generation of either epithelial-only or mesenchyme-only cultures were determined as failed differentiations. We also confirmed the robustness of this protocol by demonstrating formation of HEORs from multiple PSC lines (iPSCs 54_1, 392_3 and 115_3), with a success rate of 60-80% per line (N=3 per line, Figure S4D). Taking together, these results indicate that co-differentiating mesenchyme and epithelium in monolayer cultures can give rise to HEORs with highly organized and complex esophageal tissues that are histologically similar to the 2^nd^ trimester human fetal esophagus, that can be easily reproduced in multiple ESC and iPSC cell lines.

### Benchmarking HEORs to human fetal esophagus at single cell resolution

To comprehensively delineate the cellular composition of our cultures we performed single-cell RNA sequencing (scRNA-seq) of HEORs (Figure 2A). The majority of sequenced cells were epithelial (*CDH1*, *KRT8*), with smaller neuronal (*STMN2*, *NCAM1*, *PAX6*) and mesenchymal (*COL3A1*, *VIM*, *MGP*) populations (Figure 2B-2E). Our tissue dissociation method was optimized for epithelium, and as such most mesenchyme was lost during enzymatic dissociation. Using unbiased clustering and annotations based on enriched known markers expression, we identified 10 clusters of epithelial cells that were consistent across biological replicates (Figures 2C and 2D). There was a distinct mitotic (*TOP2A*, *MKI67*) cluster and most of the cells (60-70%) were consistent with basal (*TP63*, *COL17A1*, *PDPN*, *KRT14*, *KRT5*), suprabasal (*KRT5*, *KRT6A*, *KRT6B*), and luminal adjacent-like superficial (*KRT6A*, *KRT6B*, *KRT13*, *SPRR2D*, *GRHL3*, *IVL, CRNN*) cell identity (Figures 2C-F, Table S1), similar to our hisological analysis of HEORs and fetal esophagus. There were additional epithelial clusters that were less clearly defined in the esophageal context, including one enriched for *AQP5*, *KRT7*, and *SLPI* (Transitional/Mucin-producing/Submucosal gland/Club-like, Figure 2E and 2G), as well as rarer populations expressing *FOXJ1*, *NKX2-1*, or *CLDN18* (Ciliated, Figure 2E and 2H). Some of these mark adjacent endodermal-derived tissues including the lung and the stomach (Clusters 7 and 8, Figure 2C and 2E), suggesting a small proportion of adjacent tissues may exist within HEOR cultures.

**Figure 2.**
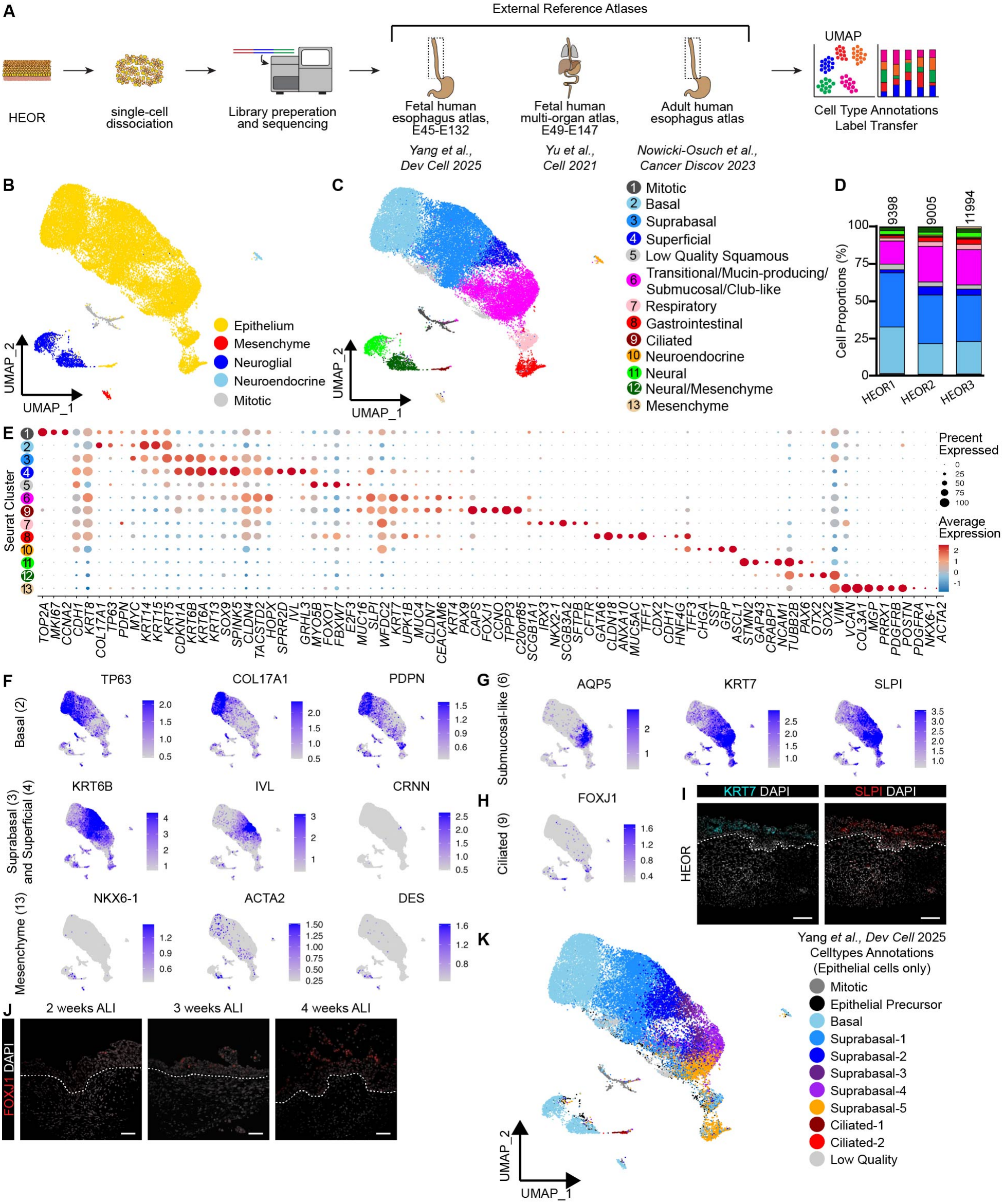
Single cell transcriptomics confirmed the cellular identity within HEOR cultures. **A.** Schematic of scRNA sequencing of HEOR. HEOR were enzymatically dissociated to single cell and sequenced. Three published human fetal and adult atlases were used in data analysis. **B-C.** Uniform Manifold Approximation and Projection (UMAP) visualization of day 50 HEOR cultures colored by broad cell populations (**B**) or annotated Seurat clusters (**C**). **D.** Cluster proportion across three biological replicates. **E.** Relative expression and proportion of highly cluster enriched genes. **F.** Expression of known esophageal markers, including basal cells (*TP63*, *COL17A1*, *PDPN*), suprabasal (KRT6B) and superficial (*IVL*, *CRNN*) epithelial cells, and mesenchyme (*NKX6-1*, *ACTA2*, *DES*) cells. **G.** Expression of transitional/mucin-producing/submucosal-like markers (*AQP5*, *KRT7*, *SLPI*) cells**. H.** Expression of ciliated cell marker FOXJ1. **I**. Representative IF images of KRT7 and SLPI in HEOR. **J.** Representative IF images of FOXJ1 in 2-, 3- and 4-weeks ALI HEOR. **K.** Label transfer of epithelial cell type annotations identified in esophagus fetal atlas (Yang *et al.* 2025) overlaid on HEOR UMAP. Scale bar: I-100μm, J-50μm.

We then comprehensively benchmarked HEOR cultures to several published human fetal and adult single cell atlases ^45,47,48^ (Figure 2A). First, we utilized a 1^st^ and 2^nd^ trimester fetal esophageal epithelial-only reference atlas ^45^ and performed a label transfer of its cell types onto our dataset, which largely confirmed our cluster annotations and marker expression (Figure 1K and S5A-S5C). The HEOR cultures had cells consistent with the basal and all five of the fetal suprabasal subtypes identified in the fetal esophagus, including suprabasal-4 and −5 which express *KRT7*, *SLPI*, *WFDC2*, *UPK1B*, and *TFF3* similar to our clusters 6-8. Additionally, our cluster 9 was consistent with newly described fetal esophageal ciliated cells (*FOXJ1*, *CCNO*, *TPPP3*, *RSPH1*) ^45^. We confirmed these SLPI, KRT7, and FOXJ1 cells were present following 4 weeks ALI (Figures 2I and 2J). The HEOR epithelial cells largely mapped onto 2^nd^ trimester fetal esophageal samples, also consistent with our immunofluorescence analysis (Figure S5C). These data support that HEORs epithelium faithfully recapitulates the 2^nd^ trimester-like fetal human esophagus.

While it was clear the majority of epithelial cells were esophageal fetal in nature, we wanted to further benchmark the cultures against a broader endodermal tissue atlas, which included esophagus, lung, stomach, intestine, and colon, as well as adult gastroesophageal atlas ^48,49^ (Figure 2A). Using the fetal endodermal tissue atlas as a reference ^47^, both trained random Forest classifier and label transfer confirmed the HEOR epithelium were most like the 2^nd^ trimester esophagus (Figure S5D-S5F), and that approximately 90% of the epithelium was esophageal. However, the remaining epithelial cells in clusters 6, 7, 9, and 10 were similar to tracheal/respiratory epithelium, while cluster 8 was similar to stomach (Figure S5E and S5F). Interestingly, a comparison to the adult atlas identified a cluster of cells similar to human submucosal glands of the distal esophagus (Figure S5G). While no submucosal structures were observed in HEOR or fetal esophagus ^50^, common markers including SLPI, KRT7, *WFDC2*, *AQP5*, *CLDN10*, and *TFF3* were expressed in fetal esophagus and in HEOR cultures, which has not been reported in iPSC derived HEOs (Figure 2E-J). Lastly, one common off target of GI organoids is neural ^51^, which we similarly observed in HEORs. Together, these transcriptional analyses support the esophageal identity and relative maturity of HEOR cultures compared to *in vivo* tissues.

### Using HEORs to model genetic forms of Gastrointestinal mispatterning/metaplasia observed in a patient with RFX6 mutations

Genetic contributions to BE have been observed in different patient populations ^52–54^, so we investigated if HEORs could be used to study genetic contributions to metaplasia. We recently identified a Mitchell-Riley syndrome patient with compound heterozygous mutations in the transcription factor RFX6 (Figure S6A) ^55^. While we observed the expected pathologies associated with this gene, including gastric cells in the duodenum and loss of human intestinal enteroendocrine cells ^55^, we surprisingly identified that patient biopsies showed gastrointestinal metaplasia in the mid-esophagus. We observed ectopically expressed gastric (CLDN18, MUC5AC, MUC6, PGC, PGA3, ATP4B) and to a lesser extent intestinal (CDH17, MUC2, CDX2) markers, as well as markers of both stomach and intestine (HNF4α and PDX1) in the RFX6-mutant patient esophagus biopsies, which are absent in healthy controls (Figures 3A, S6B). These biopsies suggest that while gastric metaplasia was predominant, lesions had some regions of mixed metaplasia.

**Figure 3.**
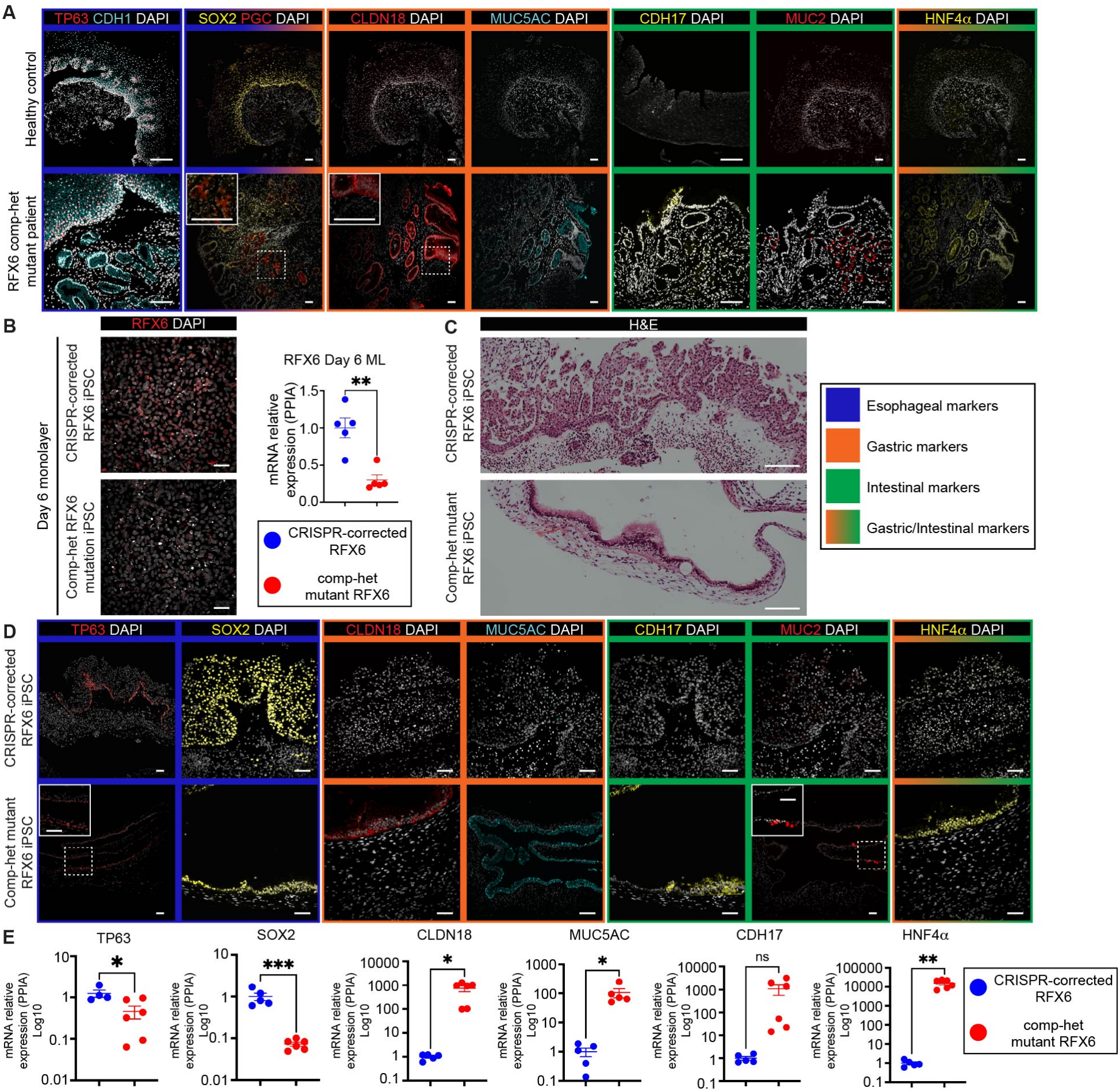
HEOR cultures can recapitulate esophageal phenotype of patient with RFX6 compound-heterozygous mutation. **A.** Representative IF images of healthy (top) and RFX6 comp-het patient’s (bottom) esophageal biopsies showing expression of esophageal (blue background-TP63, SOX2), gastric (orange background-PGC, CLDN18, MUC5AC), intestinal (green background-CDH17, MUC2) and gastric/intestinal (orange/green background-HNF4α) markers. **B**. Representative IF images (left) and relative transcript expression (normalized to PPIA, right) of RFX6 in Day 6 monolayers, differentiated from compound-heterozygous RFX6 mutation carrier derived iPSC and CRISPR-corrected iPSC. **C.** Representative H&E images of CRISPR-corrected RFX6 and comp-het RFX6 iPSC-derived HEOR. **D.** Representative IF images of CRISPR-corrected (top) comp-het (bottom) RFX6 iPSC-derived HEROs of esophageal (TP63, SOX2), gastric (CLDN18, MUC5AC), intestinal (CDH17, MUC2) and gastric/intestinal (HNF4α) markers. **E.** Relative transcript expression (normalized to PPIA, Log scale) of esophageal (TP63, SOX2), gastric (CLDN18, MUC5AC), intestinal (CDH17) and gastric/intestinal (HNF4α) markers in CRISPR-corrected RFX6 and comp-het RFX6 derived HEORs. All HEOR images are at 4 weeks ALI. Inset in A (PGC, CLDN18) and D (TP63, MUC2) show higher magnification view of the boxed area. Scale bars: A-50μm (CLDN18, HNF4α, MUC5AC,) and 100μm (TP63 and CDH17), E-100μm, D-50μm. Data at F are presented as mean ± SEM, statistical significance was assessed by Student’s t-test. ns-nonsignificant, *P<0.05, **P<0.01, N=3.

We next determined if HEORs derived from iPSCs from this patient could recapitulate the metaplasia observed in patient biopsies. As a control, we used an isogenic line where the paternal allele was CRISPR-edited back to a wild type RFX6 (Figure S6A) ^55^ and confirmed that RFX6 was robustly expressed in day 6 anterior foregut monolayer from CRISPR-corrected line (Figure 3B), as compared to the RFX6 patient line. RFX6 mutant HEORs, while containing mostly normal esophageal epithelium (expressing KRT5, COL17A1, TP63 and SOX2), did contain lesions expressing gastric and to a lesser extent intestinal markers, similar to what was obsereved in patient’s biopsies (Figures 3D-3E, S6C-S6D). At the mRNA level, we observed expression of esophageal markers *TP63*, *SOX2*, *KRT5*, *COL17A1* in both RFX6 mutant and CRISPR-corrected derived organotypic rafts, although some esophageal markers like *SOX2* and *TP63* were expressed at lower levels in mutant rafts (Figure 3E). Taken together, these results indicate that HEORs are suitable to model genetic factors that play a role in the development of esophageal disease.

### Mimicking acid reflux *in vitro* triggers a Barrett’s esophagus phenotype in HEORs

Barrett’s esophagus (BE) develops in response to gastroesophageal reflux disease (GERD) ^21,56,57^, where chronic reflux of acids and bile salts to the distal esophagus triggers the conversion of stratified esophageal epithelium into columnar epithelium expressing gastric and intestinal markers ^17,58,59^ (Figure 4A). Current models for BE are limited by species-specific anatomical differences and reliance on either simplistic esophageal cell monolayers or biopsies from metaplastic lesions, making it difficult to study early disease mechanisms ^32,49,60–64^. Since iPSC-derived HEORs allow for easy access to the luminal epithelium, to determine if experimentally inducing chronic gastric reflux-induced injury would trigger BE-like pathologies, the luminal face of HEOR epithelium was exposed to acidic media (pH 4) that were supplemented with three bile salts-Deoxycholic acid, Glycocholic acid and Taurocholic acid (100μM each), for 10 minutes per day, for one, two and three weeks (Figure 4B) ^61,65,66^. HEORs were exposed to media at neutral pH (7) without bile salts, for 10 minutes daily, as a control. In HEORs exposed to reflux conditions, we histologically observed focal areas where stratified epithelium had transitioned to columnar epithelium even after 1 week of exposure, with increasing amount of transitioning epithelium with longer exposure times (Figure 4C).

**Figure 4.**
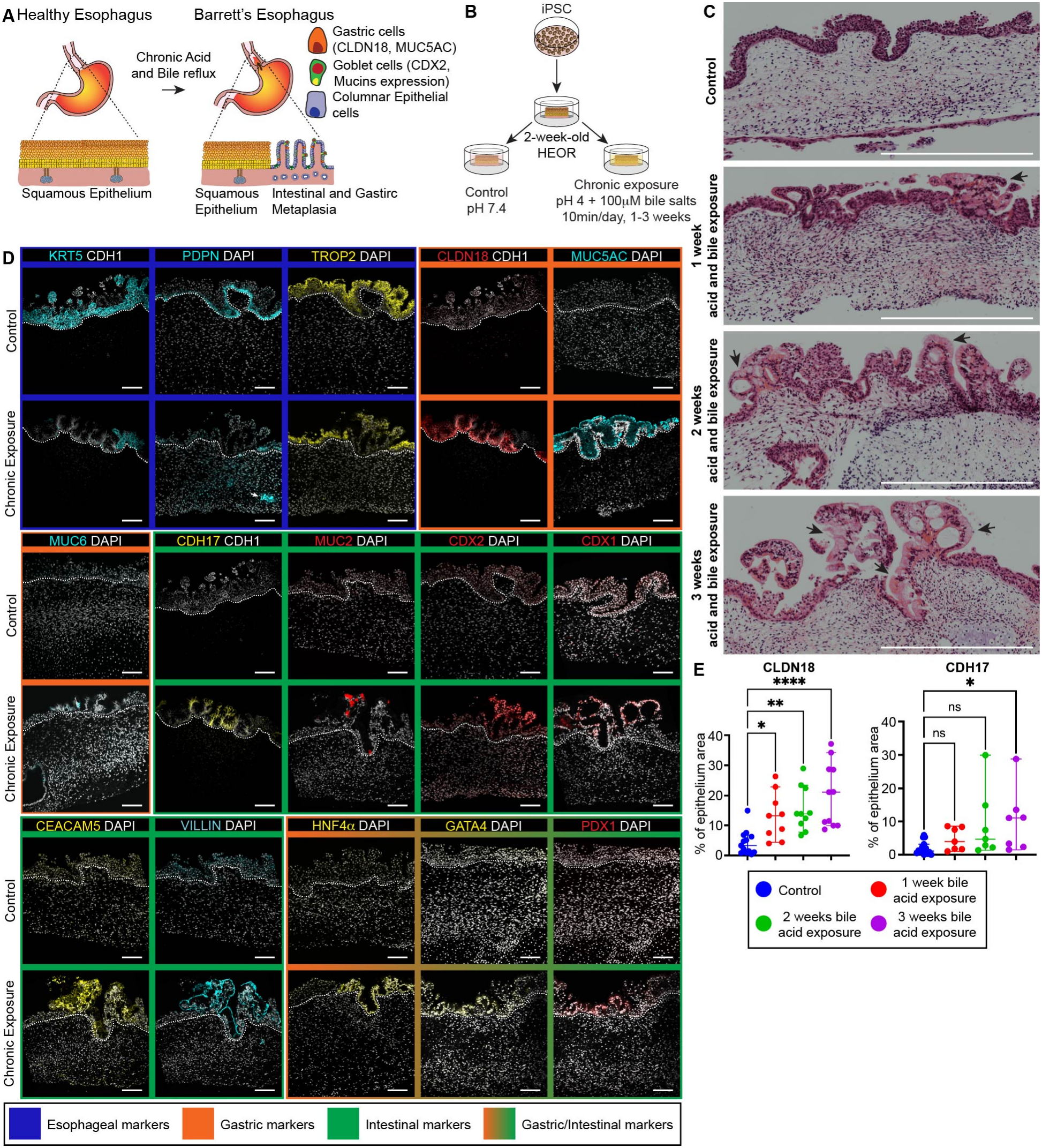
Chronic exposure of HEOR epithelium to bile acids and low pH caused activation of gastrointestinal markers. **A.** Schematic of how gastric reflux and exposure of the distal esophagus to stomach acids and bile salts results in gastric and intestinal metaplasia (appearance of columnar epithelial cells and mucin producing cells like Goblet cells), known as Barrett’s esophagus (BE). **B.** Experimental design for modelling gastric reflux-induced BE using HEOR. 2-week ALI HEORs where chronically exposed to acidic environment. Control rafts were exposed to neutral pH environment. **C.** Representative H&E images of 1, 2 and 3 weeks of chronically exposed HEOR compared to control-treated HEOR. Arrows mark stratified to columnar epithelial transitions in treated HEORs. **D.** Representative IF images of control (top) and chronically exposed HEORs (bottom) showing expression of esophageal (blue background-KRT5, PDPN, TROP2), gastric (orange background-CLDN18, MUC5AC, MUC6), intestinal (green background-CDH17, MUC2, CDX2, CDX1, CEACAM5, VIL1) and gastric/intestinal (orange/green background-HNF4α, GATA4, PDX1) epithelial markers. White dashed line marks epithelium and mesenchyme border. **E.** Quantification of percentage of epithelial area (CDH1^+^) co-expressing CLDN18, and CDH17 in control and chronically exposed rafts. Scale bars: C-500μm, D-100μm. Data at E is presented as mean ± SEM, statistical significance was assessed by one-way ANOVA, ns-nonsignificant, *P<0.05, **P<0.01 ****P<0.0001, N=4.

Cellular changes were assessed by immunostaining and indicated the loss of esophageal specific markers (KRT5, PDPN TROP2) in areas of the epithelium that went through stratified to columnar transition (Figure 4D). Those areas also gained expression of various gastric (CLDN18, MUC6, MUC5AC) and intestinal markers (CDH17, MUC2, CDX2, CDX1 and VIL1) and gastric and intestinal transcription factors (HNF4α, GATA4 and PDX1) (Figures 4D-E). While most cells expressed either gastric or intestinal markers, some cells expressed both, suggesting an incomplete metaplasia. Consistent with this, CEACAM5, described to be an incomplete intestinal metaplasia/dysplasia marker associated with gastric cancer ^67,68^, is also expressed in chronically exposed HEOR cultures (Figure 4D). Interestingly, while epithelial PDPN is reduced, it was ectopically gained in exposed HEOR mesenchyme (Figure 4D, white arrow in PDPN IF), which was recently reported to be ectopically expressed in fibroblasts in biopsies of BE patients ^69^, indicating a faithful recapitulation of patient’s phenotype.

We then used the HEOR system to investigate the molecular processes that occur when reflux injury triggers transformation of esophageal epithelium to BE using bulk RNA-sequencing (RNA-seq) of control, 1-, 2- and 3-weeks (1WK, 2WKs, 3WKs) chronically exposed rafts (Figure S7A). The majority of differentially expressed genes (DEGs, adjusted p-value <0.1) at weeks 1 and 2 (97% at 1 week and 79.2% at 2 week) were downregulated stratified epithelial markers including *IVL*, *KRT10*, SPRR2E, SCGB3A1, and *SPINK5* (Figures 5A), indicating that dedifferentiation is the initial response to injury. Interestingly, *OLFM4* was one of the few upregulated genes at 2WKs, which has been linked to early intestinal-like metaplasia in the esophagus and stomach ^48,49,70,71^. By 3WKs, injured HEORs had significant up-regulation of many gastric/pyloric (*CLDN18*, *ANAX10*, *PDX1*, *HNF1B, LYZ, MUC1*) and intestinal (*OLFM4*, *CDX1*, *HNF4A*, *VIL1*, *ACE2*, *RBP2, PRDM16*) markers (Figures 5A, S7B, Table S2). This was at the expense of esophageal epithelial markers from nearly every cellular subtype, including *KRT14*, *KRT6A*, *KRT13*, *IVL*, *CRNN*, *LORICRIN*, *AQP5*, *GRHL3*, *TPPP3*, and *FOXJ1,* which were all down-regulated in the 3WKs chronically exposed HEORs.

**Figure 5.**
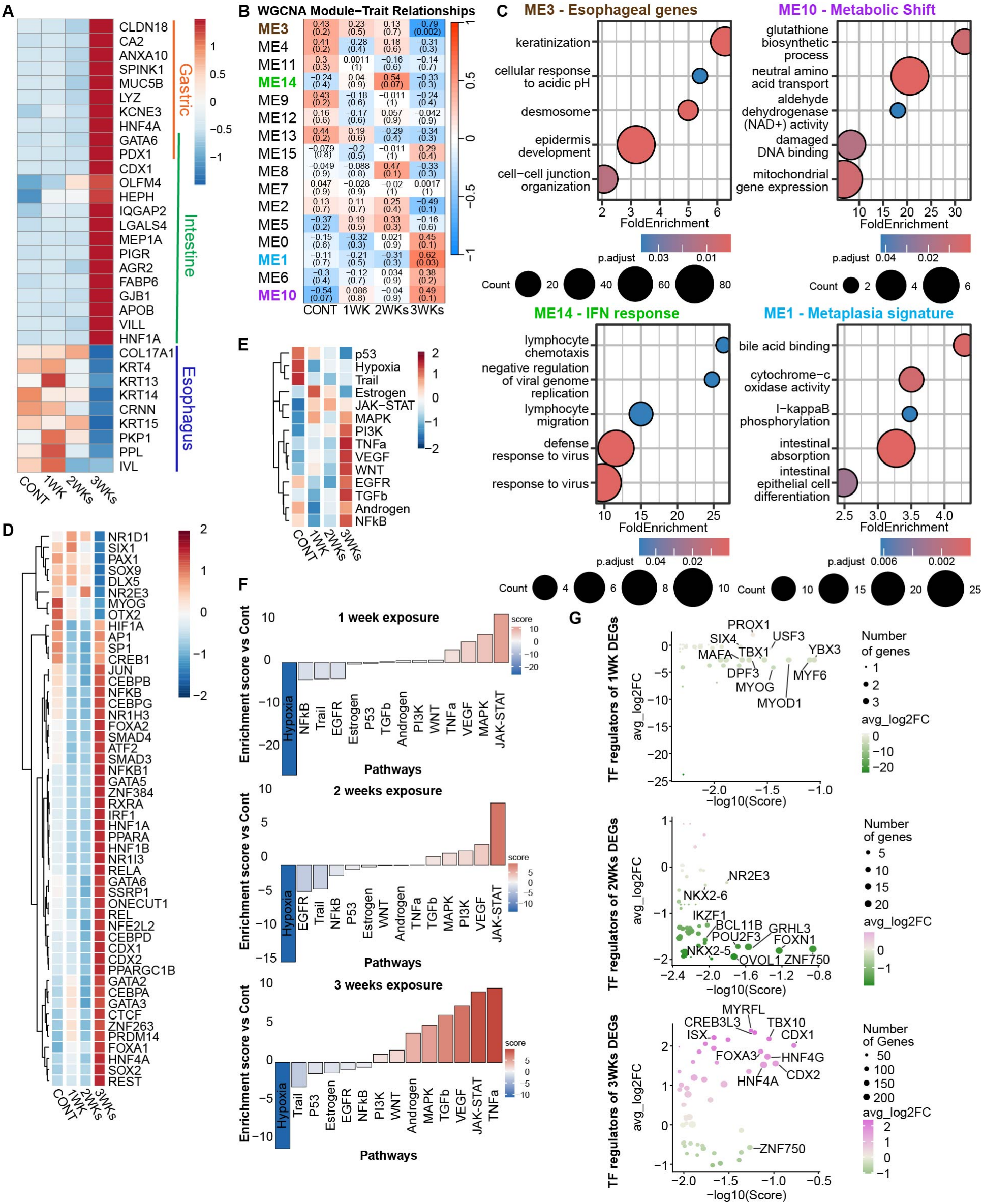
Time course analysis of BE-HEOR model reveals pathways that are temporally altered in response to reflux injury. **A.** Heatmap of the mean of selected differentially expressed genes (DEG). **B.** Heatmap showing Module-Trait Relationaps for WGCNA modules. ME3 (brown), ME10 (purple), ME14 (green), and ME1 (blue) were further considered. **C.** Selected GO terms for selected WGCNA modules. **D.** Heatmap showing activity of top 50 variably active TFs identified by decoupleR. **E.** Heatmap showing activity of signaling pathways identified by decoupleR. **F.** Up and downregulated signaling pathways by activity at each timepoint of bile acid treatment relative to control. **G.** TF regulators of DEGs at each timepoint of bile acid treatment identified by ChEA3. N=3 biological replicates.

To better understand gene sets that may be co-regulated during the time course of acid treatment, we also performed weighted gene co-expression analysis (WGCNA) ^72^. This identified four gene modules of interest (module-trait correlation absolute value >0.5, p<0.1) (Figure 5B-C, Figure S7C, Table S3). The ME3 (brown) module progressively decreases over the time course of bile acid treatment and includes many esophageal genes/terms (*KRT5, KRT14, IVL*, *AQP5*, *FOXJ1*). Enriched gene ontology (GO) terms for this module also includes cell-cell junction and desmosomes. In line with this, media can be observed leaking up through the ALI during the time course of bile acid treatment, potentially indicating a damaged barrier (data not shown). The ME10 (purple) module is negatively associated with the control condition but becomes derepressed upon bile acid treatment (Figure 5B). ME10 (purple) is associated with GO suggestive of increased access to oxygen (Figure 5C). Subsequently, there is a transient spike in ME14 (green) which is an interferon gene module with genes such as *DHX58, IFI44, IFIT1, IFI6*. Interestingly, it has been reported that bile acids can induce an interferon response downstream of mitochondrial dysfunction ^73^, and that bile salts can induce reactive oxygen species in esophageal squamous cells ^74^, which may explain some of these observations. Last, the ME1 (blue) is positively associated with 3WKs of bile acid injury and consists of gastrointestinal markers/terms and inflammation (I-kappaB phosphorylation term enrichment).

To understand what upstream factors may be driving the induction of metaplasia, we next employed two complementary approaches. First, we assayed the global expression of all genes using the decoupler ^75^ curated networks of transcription factors (TFs) and signaling pathway source-target interactions (Figure 5D-F, Figure S7D-F, Table S4). After 1WK of treatment, the largest change is a decrease in hypoxia signaling. In agreement with this, the HIF1A TF activity was decreased. NFKB and NFKB1 TF activity were both enriched at 3WKs of treatment, which was suggested as a mediator of reflux-induced inflammation in esophageal epithelial cells ^76–78^. Across all timepoints, JAK-STAT signaling was higher relative to control, consistent with elevated phosphorylated-STAT3 in BE patients ^79–81^, whereas after prolonged bile acid exposure and formation of intestinal metaplasia, WNT and TGFβ signaling were increased (Figure 5E-F). Second, we performed a targeted TF regulator analysis using identified DEGs at 1, 2, and 3WKs of bile acid exposure using ChEA3 ^82^. This identified known TFs and their downstream target genes that were coordinately regulated (Figure 5G, Table S5). At 1WK, many of these TFs are mesenchyme/mesodermal related TFs (MYOG, MYOD1, MYF6). At 2WKs, this includes ZNF750, a direct TP63 target ^83^ associated with supressing inflammation responses in skin ^84^. At 3WKs, the targets of gastrointestinal TFs including CDX2, HNF4A and others are upregulated.

These transcriptional changes were reported in BE patient’s biopsies, when compared to healthy esophagus biopsies. These data indicate that HEOR cultures exposed to acidic insult undergoes an early dedifferentiation, followed by differentiation into gastric and intestinal cell types and that HEORs are a suitable to model early Barrett’s esophagus-like transitional states observed in patients. We propose that after 1WK of bile acid exposure, there are barrier disruptions that result in a metabolic shift (thus the decrease in hypoxia signaling/HIF1A activity) followed by early downregulation of esophageal markers by 2WKs together with activation of an interferon Ultimately, patches of metaplasia are established by 3WKs of bile acid treatment (Figure 6).

**Figure 6.**
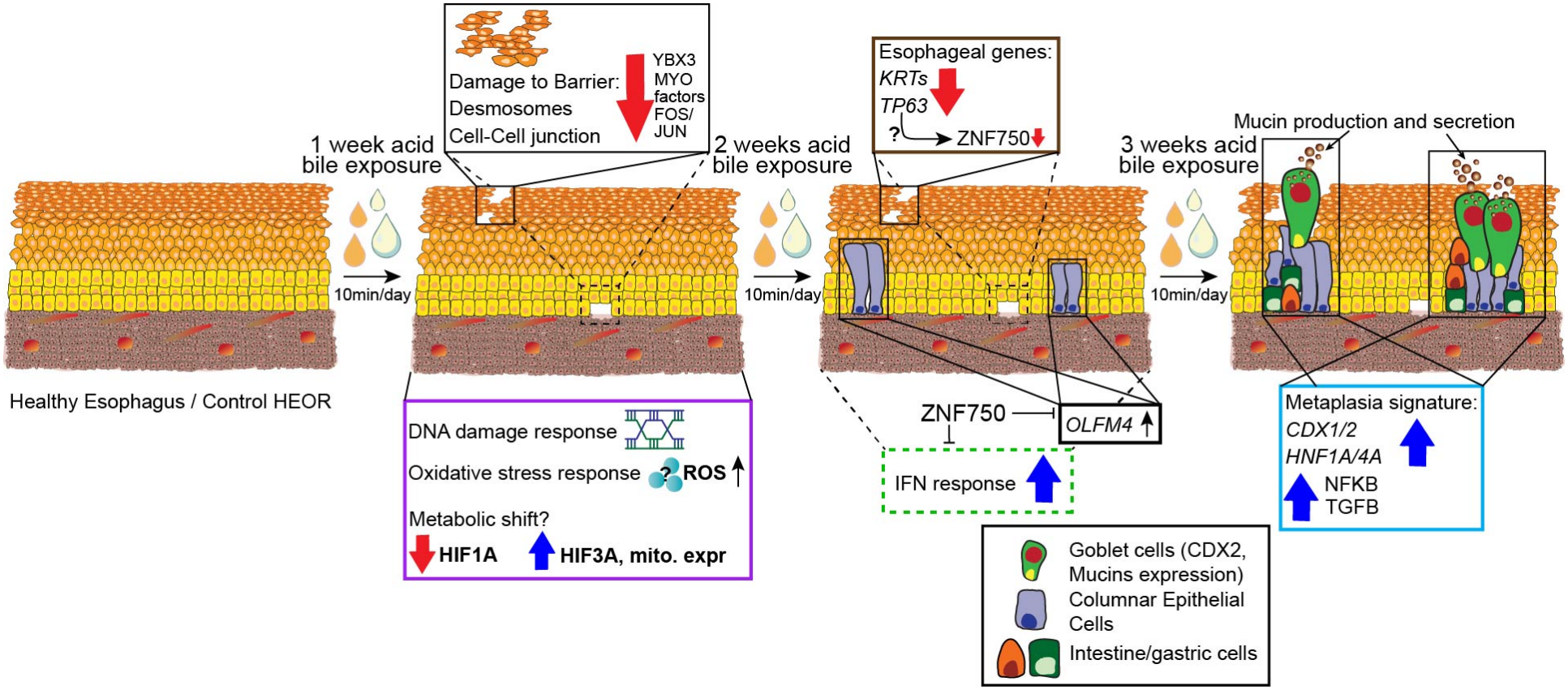
Schematic summarizing temporally distinct molecular changes in HEORs in response to gastric reflux model. The main pathways that change in weeks 1, 2 and 3 and the possible implication in the formation of Barrett’s esophagus.

## Discussion

Human embryonic/pluripotent stem cell (hESC/hPSC)-derived organotypic cultures, such as organoids and raft cultures, offer a promising model system for studying human organ development and disease due to their ability to recapitulate human organ physiology. Knowledge accumulated from animal model studies on organ development informs the direct differentiation of hPSCs into specific organ lineages. Our previously published HEO protocol yielded multicellular cultures with highly differentiated esophageal epithelium but lacked other crucial components, like the esophageal stroma, ENS and immune cells ^37,38^. While these components could be separately differentiated from hPSCs and introduced into epithelial-only HEOs, this approach necessitated multiple cell lines, intricate planning, and precise recombination timelines ^40^. Furthermore, HEOs prevent easy access to the epithelium, as it is lumen facing, requiring microinjection into HEO lumen, a delicate and laborious procedure. Here, we present a complex esophageal cultures through the co-differentiation of epithelium and mesenchyme compartments from the same culture. We achieved this by modifying our previous protocol to produce a larger population of mesenchymal cells and utilizing the entire cell population as a source, rather than relying solely upon spontaneously arising spheroids. Whie HEOR cultures still lack components such as ENS and immune cells, these cells can be added separately to introduce more complexity.

The HEOR culture system closely resembles the cellular organization of the human fetal esophagus, featuring a stratified epithelium with proliferating basal cells and differentiated suprabasal cells and a mesenchyme expressing esophageal mesenchyme lineage specific markers and markers of differentiated muscles. Single cell RNA-sequencing analysis identified the presence of a submucosal gland-like cell population, previously not reported in hPSC-derived esophageal cultures. Furthermore, we identified a small population of ciliated cells. A recent intensive analysis of early development of the human esophagus identified two distinct differentiation programs in the esophagus epithelium. In one, basal cells directly differentiated to stratified squamous epithelial cells, while the other non-canonical program transitioned through a population of ciliated cells that were later differentiated to squamous epithelial cells, with all ciliated cells extinct by mid 2^nd^ trimester ^45^. The presence of ciliated cells in HEOR, which was also verified by immunostaining, underscore the fetal nature of the tissue. However, the presence of late differentiation markers, like CRNN, IVL and KRT4, indicated the presence of cells representing various developmental stages.

While HEOR cultures exhibit fetal characteristics, previous studies on other gastrointestinal organoids have shown that transplantation into the kidney capsule of mice provides an environment conducive to tissue maturation ^85^. Presence of mesenchyme drastically improved organoids’ survival post transplantation ^40^. The mesenchyme in our HEOR cultures should allow us to investigate whether *in vivo* transplantation supports HEOR maturation, which was not possible with epithelial-only HEO, as was previously reported for other GI iPSC-derived organoids.

We assessed the ability of our HEOR system to model esophageal diseases. First, Our HEOR system was utilized to mimic a patient’s disease features, that were identified in esophageal biopsies of a patient with compound heterozygous RFX6 mutations presenting esophageal gastric and intestinal metaplasia, using patient-derived iPSCs. By contrast, CRISPR-corrected HEORs rescued the metaplastic phenotype. RFX6 is expressed at very early stages of esopahgus development, and was recently found to be a direct target of RA, which induces RFX6 expression, regulating tissue identity by inhibitin the WNT and BMP pathways ^86^. RFX6 also positevly regulates PDX1 expression ^55,86^, therefore further investigation is necessary to explain PDX1 upregulation in the esophagus of RFX6 hetrozgouz-compound mutant patient and HEORs.

Next, we utilized our model system to model and mimic *in vivo* features of BE, a form of incomplete intestinal metaplasia comprising both gastric and intestinal lineage markers. Chronic exposure of the HEOR epithelium to an acidic environment, in the presence of bile salts, was sufficient to model early BE-like transitions. As observed in the distal esophagus of BE patients, patches of HEOR epithelium underwent transition to a columnar phenotype, as well as gastric and intestinal metaplasia. Our RNA-seq analysis suggests that HEOR first undergo a de-differentiation event at earlier time points, which then allows for the gastric and intestinal metaplasia markers to emerge by 3-weeks of acid exposure. This could be related to barrier damage and changes in metabolism (Figure 6). This supports the utility of the model for future mechanistic studies into the cellular and molecular mechanisms underlying the emergence of BE metaplastic phenotypes, which has not been previously possible. It also underscores that our HEOR provide a platform in which to elucidate mechanisms (epigenetic, genetic) that drive cellular plasticity in Barrett’s esophagus.

Previously reported *in vitro* models for BE used cell cultures derived from esophageal 2D cell lines and BE patients’ biopsies ^32,61,87,88^. It is unclear what the length of chronic exposure that occurs prior to diagnosis, but it is believed that years of exposure precede BE diagnosis. Therefore, *in vitro* models using BE biopsies overlook early changes in the esophagus epithelium resulting from acid exposure and thus may obscure important risk factors as well as potential therapeutic targets. Using iPSC-derived HEOR mitigate this and allow us to study disease initiation and early cellular transcriptomic changes.

Acid exposure also resulted in changes to exposed HEOR mesenchyme, indicated by ectopic upregulation of PDPN in chronically exposed rafts, compared to control, where PDPN is restricted to the basal layer. This result mimics recent findings in BE patients’ biopsies of ectopic expression of PDPN in fibroblasts, and is suggested to have a role in remodeling the microenviornment associated with progression to EAC ^69^. PDPN presence in cancer associate fibroblasts of Esophagus Squamous Cell Carcinoma (ESCC), as well as other cancers, including pancreas, lung, oral, gastric and colorectal cancers, was correlated with poor prognosis ^89–96^. Presence of mesenchyme in our HEOR cultures and the ectopic expression of PDPN in the mesenchyme after chronic exposure will allow us to investigate PDPN role in BE progression into EAC and serve as another indication for the importance of more complex cultures when modeling human diseases. Further analysis of our BE assay, using scRNA-sequencing and comparing changes in mesenchyme post chronic exposure to mesenchyme of BE patients’ biopsies, might allow for the identification of new prognostic tools, as well as identifying the role the mesenchyme might take in disease initiation and progression.

Our HEOR system will allow us to investigate possible risk factors for BE patients in developing EAC, by generating HEOR from BE patients-derived iPSCs, comparing to HEORs of BE patients that developed EAC. Understanding the proteomic signature of these patients might identify new risk factors as well as new therapeutic targets that can improve existing monitoring of BE patients and lead to early EAC diagnosis and improve patient’s prognosis.

Moving forward, we will be able to increase culture complexity by incorporating other cell types, like NCC-derived ENS and immune cells, as was previously reported for other GI organoids, to achieve even greater resemblance to human esophageal physiology^97–99^ and study the role these cells might play in disease initiation and progression. For example, introduction of immune cells like eosinophils can be used to model eosinophilic esophagitis and identify new therapeutic treatments. Thus, HEORs, which is composed of both epithelium and mesenchyme, represents a more complex *in vitro* model for studying human esophageal physiology and pathobiology. HEOR can faithfully recapitulate disease phenotypes, including Barrett’s esophagus and congenital defects associated with RFX6 mutation, providing a versatile platform for investigating esophageal development, and disease mechanisms and eventually for translational biomarker and therapeutic approaches.

## Limitation of the study

iPSC-derived cultures can be variable between differentiation as well as between biological replicates. The fetal nature of HEOR cultures and the existance of cells of gastric and respiratory lineage might influence the results and results’ interpretation. Single cell dissociation methods used in the manuscript favoured epithelial cells, therefore not all cell types in the culture were analyzed to the same extant. Comparision to samples of fetal esophagus were limited by state laws which allows the use of only naturally occurring miscarriges, which resulted in limited age, number abd quality of samples.

## Supporting information

Table S1-DEG_scRNAseq_HEOR

Table S2-DEG_bulkRNA_BE_HEOR

Table S3-WGCNA_bulkRNA_BE_HEOR

Table S4-decoupler_bulkRNA_BE_HEOR

Table S5-chea3_bulkRNA_BE_HEOR

Table S6-Primer list

## Acknowledgments

We thank the members of the Wells and Zorn laboratories for reagents and feedback. We acknowledge core support from the CCHMC Bioimaging and Analysis Facility (RRID:SCR_022628), Pluripotent Stem Cell Facility (RRID:SCR_022634), Single Cell Genomics Facility (RRID:SCR_022653), Integrated Genomic and Microbiome Sequencing (RRID:SCR_022630) and Integrated Pathology Research Facility (RRID:SCR_022637). We thank Dan O Kechele, Baily AT Weatherbee for RNA sequencing analysis as well as essential feedback in manuscript preparation. We thank Konrad Thorner for help in bulk RNA analysis. We thank Matt Kofron and Amanda Barboza of the Bio-imaging and Analysis Facility (CCHMC) for training and guidance, Amy Pitstick and Chris Mayhew from the Pluripotent Stem Cell Facility for cultures and reagents, and Kelly Rangel and Shawn Smith from the Single Cell Genomics Facility for scRNA-seq library preparation and advice. We would like to thank Ying Yang and Anthony E. Oro for discussion and material access. We would like to thank the RFX6 patient who participated in the study, and we thank the Discover Together Biobank for support of this study, as well as participants and their families, whose help made this work possible. This research was supported by the grants from the NIH, R01CA272903 (J.M.W.), P01HD093363 (J.M.W., A.M.Z.), P30CA013696, the Shipley Foundation (J.M.W.), and the Allen Foundation (J.M.W.). We also received support from the Digestive Disease Research Center (P30 DK078392).

## Author contribution

Conceptualization: V.S., J.M.W.; Data curation: V.S, D.O.K, B.A.T.W.; Formal analysis: V.S., D.O.K., B.A.T.W.; Funding acquisition: J.M.W.; investigation: V.S., J.G.; Methodology: V.S., D.O.K., B.A.T.W., Supervision: V.S., J.M.W.; Visualization: V.S, D.O.K., B.A.T.W.; Writing – original draft: V.S., J.M.W.; Writing – review & editing: V.S., D.O.K., B.A.T.W., K.J.D., M.K., A.K.R., A.M.Z. and J.M.W.

## Declaration of generative AI and AI-assisted technologies in the writing process

AI tools (ChatGPT and co-pilot) were used for minor text editing. Image acquisition and analysis was done using NiS Element software, that uses AI-assited denoising tools.

## STAR METHODS SUMMARY

- KEY RESOURCE TABLE
- **EXPEIMENTAL MODELS AND STUDY PARTICIPANT DETAILS**

- Human ESC/iPSC lines and maintaenance
- RFX6 patient information and recruitment
- Human esophagus fetal tissue
- METHOD DETAILS

- CRISPR/CAS9 correction
- Differentiation of hPSC into human esophageal lineage monolayers for monolayer analysis
- Differentiation of hPSC into human esophageal organotypicraft (HEOR) cultures
- Gastroesophageal reflux injury in HEOR
- Tissue processing for immunohistochemistry and immunofluorescent analysis
- RNA extraction, cDNA production and qPCR analysis
- RNA sequencing
- Bulk RNA-seq analysis
- HEOR dissociation for sing cell RNA-sequencing
- Single cell library preparation, RNA-sequencing and analysis
- Microscopy
- QUANTIFICATION AND STATISTICAL ANALYSIS

- Statistics
- Image processing and analysis
- RESOURCE AVAILABILITY

Data and code availability

## References

1. Jacobs, I.J., Ku, W.Y., and Que, J. (2012). Genetic and cellular mechanisms regulating anterior foregut and esophageal development. Dev. Biol. 369, 54–64. 10.1016/j.ydbio.2012.06.016.

2. Que, J. (2015). The initial establishment and epithelial morphogenesis of the esophagus: a new model of tracheal–esophageal separation and transition of simple columnar into stratified squamous epithelium in the developing esophagus. WIREs Dev. Biol. 4, 419–430. 10.1002/wdev.179.

3. Fausett, S.R., and Klingensmith, J. (2012). Compartmentalization of the foregut tube: developmental origins of the trachea and esophagus. Wiley Interdiscip. Rev. Dev. Biol. 1, 184–202. 10.1002/wdev.12.

4. Gopalakrishnan, S., Comai, G., Sambasivan, R., Francou, A., Kelly, R.G., and Tajbakhsh, S. (2015). A Cranial Mesoderm Origin for Esophagus Striated Muscles. Dev. Cell 34, 694–704. 10.1016/j.devcel.2015.07.003.

5. Kishimoto, K., Tamura, M., Nishita, M., Minami, Y., Yamaoka, A., Abe, T., Shigeta, M., and Morimoto, M. (2018). Synchronized mesenchymal cell polarization and differentiation shape the formation of the murine trachea and esophagus. Nat. Commun. 9, 2816. 10.1038/s41467-018-05189-2.

6. Edwards, N.A., Shacham-Silverberg, V., Weitz, L., Kingma, P.S., Shen, Y., Wells, J.M., Chung, W.K., and Zorn, A.M. (2021). Developmental basis of trachea-esophageal birth defects. Dev. Biol. 477, 85–97. 10.1016/j.ydbio.2021.05.015.

7. Zhang, Y., Bailey, D., Yang, P., Kim, E., and Que, J. (2021). The development and stem cells of the esophagus. Dev. Camb. Engl. 148, dev193839. 10.1242/dev.193839.

8. Rosekrans, S.L., Baan, B., Muncan, V., and van den Brink, G.R. (2015). Esophageal development and epithelial homeostasis. Am. J. Physiol. - Gastrointest. Liver Physiol. 309, G216–G228. 10.1152/ajpgi.00088.2015.

9. Chen, H., Beasley, A., Hu, Y., and Chen, X. (2015). A Zebrafish Model for Studies on Esophageal Epithelial Biology. PloS One 10, e0143878. 10.1371/journal.pone.0143878.

10. Pilat, J.M., Jacobse, J., Buendia, M.A., and Choksi, Y.A. (2024). Animal models of eosinophilic esophagitis. J. Leukoc. Biol. 116, 349–356. 10.1093/jleuko/qiae043.

11. Quante, M., Abrams, J.A., Lee, Y., and Wang, T.C. (2012). Barrett esophagus: what a mouse model can teach us about human disease. Cell Cycle Georget. Tex 11, 4328– 4338. 10.4161/cc.22485.

12. Martinez-Uribe, O., Becker, T.C., and Garman, K.S. (2024). Promises and Limitations of Current Models for Understanding Barrett’s Esophagus and Esophageal Adenocarcinoma. Cell. Mol. Gastroenterol. Hepatol. 17, 1025–1038. 10.1016/j.jcmgh.2024.01.017.

13. He, J., Fang, Y., and Chen, X. (2015). Surgical Models of Gastroesophageal Reflux with Mice. J. Vis. Exp., 53012. 10.3791/53012.

14. Kapoor, H., Lohani, K.R., Lee, T.H., Agrawal, D.K., and Mittal, S.K. (2015). Animal Models of Barrett’s Esophagus and Esophageal Adenocarcinoma–Past, Present, and Future. Clin. Transl. Sci. 8, 841–847. 10.1111/cts.12304.

15. Saha, B. (2024). Prevalence of Barrett’s Esophagus and Esophageal Adenocarcinoma With and Without Gastroesophageal Reflux: A Systematic Review and Meta-analysis. 22.

16. Biswas, S., Quante, M., Leedham, S., and Jansen, M. (2018). The metaplastic mosaic of Barrett’s oesophagus. Virchows Arch. 472, 43–54. 10.1007/s00428-018-2317-1.

17. Iyer, P.G., and Kaul, V. (2019). Barrett Esophagus. Mayo Clin. Proc. 94, 1888–1901. 10.1016/j.mayocp.2019.01.032.

18. Badgery, H., Chong, L., Iich, E., Huang, Q., Georgy, S.R., Wang, D.H., and Read, M. (2020). Recent insights into the biology of Barrett’s esophagus. Ann. N. Y. Acad. Sci. 1481, 198–209. 10.1111/nyas.14432.

19. Que, J., Garman, K.S., Souza, R.F., and Spechler, S.J. (2019). Pathogenesis and Cells of Origin of Barrett’s Esophagus. Gastroenterology 157, 349–364.e1. 10.1053/j.gastro.2019.03.072.

20. Hayakawa, Y., Nakagawa, H., Rustgi, A.K., Que, J., and Wang, T.C. (2021). Stem cells and origins of cancer in the upper gastrointestinal tract. Cell Stem Cell 28, 1343–1361. 10.1016/j.stem.2021.05.012.

21. Zhang, Y., Jiang, M., Kim, E., Lin, S., Liu, K., Lan, X., and Que, J. (2017). Development and stem cells of the esophagus. Semin. Cell Dev. Biol. 66, 25–35. 10.1016/j.semcdb.2016.12.008.

22. Grommisch, D., Eenjes, E., Troost, M.L., and Genander, M. (2025). Epithelial architecture and signaling activity in the adult human esophagus. Front. Cell Dev. Biol. 13, 1632255. 10.3389/fcell.2025.1632255.

23. Wang, D.H., Clemons, N.J., Miyashita, T., Dupuy, A.J., Zhang, W., Szczepny, A., Corcoran–Schwartz, I.M., Wilburn, D.L., Montgomery, E.A., Wang, J.S., et al. (2010). Aberrant Epithelial–Mesenchymal Hedgehog Signaling Characterizes Barrett’s Metaplasia. Gastroenterology 138, 1810–1822.e2. 10.1053/j.gastro.2010.01.048.

24. Zhu, H., and Jin, R.U. (2024). The role of the fibroblast in Barrett’s esophagus and esophageal adenocarcinoma. Curr. Opin. Gastroenterol. 40, 319–327. 10.1097/MOG.0000000000001032.

25. Dunbar, K.J., Wong, K.K., and Rustgi, A.K. (2024). Cancer-Associated Fibroblasts in Esophageal Cancer. Cell. Mol. Gastroenterol. Hepatol. 17, 687–695. 10.1016/j.jcmgh.2024.01.008.

26. Muir, A.B., Lim, D.M., Benitez, A.J., Modayur Chandramouleeswaran, P., Lee, A.J., Ruchelli, E.D., Spergel, J.M., and Wang, M.-L. (2013). Esophageal epithelial and mesenchymal cross-talk leads to features of epithelial to mesenchymal transition in vitro. Exp. Cell Res. 319, 850–859. 10.1016/j.yexcr.2012.12.002.

27. Kagalwalla, A.F., Akhtar, N., Woodruff, S.A., Rea, B.A., Masterson, J.C., Mukkada, V., Parashette, K.R., Du, J., Fillon, S., Protheroe, C.A., et al. (2012). Eosinophilic esophagitis: Epithelial mesenchymal transition contributes to esophageal remodeling and reverses with treatment. J. Allergy Clin. Immunol. 129, 1387–1396.e7. 10.1016/j.jaci.2012.03.005.

28. Urbanska, A.M., Ponnazhagan, S., and Mozafari, M. (2018). Pathology, Chemoprevention, and Preclinical Models for Target Validation in Barrett Esophagus. Cancer Res. 78, 3747–3754. 10.1158/0008-5472.CAN-18-0206.

29. Kong, J., Crissey, M.A., Funakoshi, S., Kreindler, J.L., and Lynch, J.P. (2011). Ectopic Cdx2 expression in murine esophagus models an intermediate stage in the emergence of Barrett’s esophagus. PloS One 6, e18280. 10.1371/journal.pone.0018280.

30. Zhang, Y., Yang, Y., Jiang, M., Huang, S.X., Zhang, W., Al Alam, D., Danopoulos, S., Mori, M., Chen, Y.-W., Balasubramanian, R., et al. (2018). 3D Modeling of Esophageal Development using Human PSC-Derived Basal Progenitors Reveals a Critical Role for Notch Signaling. Cell Stem Cell 23, 516–529.e5. 10.1016/j.stem.2018.08.009.

31. Garman, K.S. (2017). Origin of Barrett’s Epithelium: Esophageal Submucosal Glands. Cell. Mol. Gastroenterol. Hepatol. 4, 153–156. 10.1016/j.jcmgh.2017.01.016.

32. Bus, P., Siersema, P.D., and Van Baal, J.W.P.M. (2012). Cell culture models for studying the development of Barrett’s esophagus: a systematic review. Cell. Oncol. 35, 149–161. 10.1007/s13402-012-0076-6.

33. Green, N., Huang, Q., Khan, L., Battaglia, G., Corfe, B., MacNeil, S., and Bury, J.P. (2010). The Development and Characterization of an Organotypic Tissue-Engineered Human Esophageal Mucosal Model. Tissue Eng. Part A 16, 1053–1064. 10.1089/ten.tea.2009.0217.

34. Laczkó, D., Wang, F., Johnson, F.B., Jhala, N., Rosztóczy, A., Ginsberg, G.G., Falk, G.W., Rustgi, A.K., and Lynch, J.P. (2017). Modeling Esophagitis Using Human Three-Dimensional Organotypic Culture System. Am. J. Pathol. 187, 1787–1799. 10.1016/j.ajpath.2017.04.013.

35. Kalabis, J., Wong, G.S., Vega, M.E., Natsuizaka, M., Robertson, E.S., Herlyn, M., Nakagawa, H., and Rustgi, A.K. (2012). Isolation and characterization of mouse and human esophageal epithelial cells in 3D organotypic culture. Nat. Protoc. 7, 235–246. 10.1038/nprot.2011.437.

36. Flashner, S., Yan, K.S., and Nakagawa, H. (2021). 3D Organoids: An Untapped Platform for Studying Host–Microbiome Interactions in Esophageal Cancers. Microorganisms 9, 2182. 10.3390/microorganisms9112182.

37. Trisno, S.L., Philo, K.E.D., McCracken, K.W., Catá, E.M., Ruiz-Torres, S., Rankin, S.A., Han, L., Nasr, T., Chaturvedi, P., Rothenberg, M.E., et al. (2018). Esophageal Organoids from Human Pluripotent Stem Cells Delineate Sox2 Functions during Esophageal Specification. Cell Stem Cell 23, 501–515.e7. 10.1016/j.stem.2018.08.008.

38. Shacham-Silverberg, V., and Wells, J.M. (2020). Generation of esophageal organoids and organotypic raft cultures from human pluripotent stem cells. In Methods in Cell Biology (Elsevier Inc.), pp. 1–22. 10.1016/bs.mcb.2020.04.009.

39. Bailey, D.D., Zhang, Y., Van Soldt, B.J., Jiang, M., Suresh, S., Nakagawa, H., Rustgi, A.K., Aceves, S.S., Cardoso, W.V., and Que, J. (2019). Use of hPSC-derived 3D organoids and mouse genetics to define the roles of YAP in the development of the esophagus. Development 146, dev178855. 10.1242/dev.178855.

40. Eicher, A.K., Kechele, D.O., Sundaram, N., Berns, H.M., Poling, H.M., Haines, L.E., Sanchez, J.G., Kishimoto, K., Krishnamurthy, M., Han, L., et al. (2022). Functional human gastrointestinal organoids can be engineered from three primary germ layers derived separately from pluripotent stem cells. Cell Stem Cell 29, 36–51.e6. 10.1016/j.stem.2021.10.010.

41. Spence, J.R., Mayhew, C.N., Rankin, S.A., Kuhar, M.F., Vallance, J.E., Tolle, K., Hoskins, E.E., Kalinichenko, V.V., Wells, S.I., Zorn, A.M., et al. (2011). Directed differentiation of human pluripotent stem cells into intestinal tissue in vitro. Nature 470, 105–109. 10.1038/nature09691.

42. Múnera, J.O., Sundaram, N., Rankin, S.A., Hill, D., Watson, C., Mahe, M., Vallance, J.E., Shroyer, N.F., Sinagoga, K.L., Zarzoso-Lacoste, A., et al. (2017). Differentiation of Human Pluripotent Stem Cells into Colonic Organoids via Transient Activation of BMP Signaling. Cell Stem Cell 21, 51–64.e6. 10.1016/j.stem.2017.05.020.

43. Mou, H., Vinarsky, V., Tata, P.R., Brazauskas, K., Choi, S.H., Crooke, A.K., Zhang, B., Solomon, G.M., Turner, B., Bihler, H., et al. (2016). Dual SMAD Signaling Inhibition Enables Long-Term Expansion of Diverse Epithelial Basal Cells. Cell Stem Cell 19, 217–231. 10.1016/j.stem.2016.05.012.

44. Han, L., Chaturvedi, P., Kishimoto, K., Koike, H., Nasr, T., Iwasawa, K., Giesbrecht, K., Witcher, P.C., Eicher, A., Haines, L., et al. (2020). Single cell transcriptomics identifies a signaling network coordinating endoderm and mesoderm diversification during foregut organogenesis. Nat. Commun. 11, 4158. 10.1038/s41467-020-17968-x.

45. Yang, Y., McCullough, C.G., Seninge, L., Guo, L., Kwon, W.-J., Zhang, Y., Li, N.Y., Gaddam, S., Pan, C., Zhen, H., et al. (2025). A spatiotemporal and machine-learning platform facilitates the manufacturing of hPSC-derived esophageal mucosa. Dev. Cell 60, 1359–1376.e10. 10.1016/j.devcel.2024.12.030.

46. Kishimoto, K., Iwasawa, K., Sorel, A., Ferran-Heredia, C., Han, L., Morimoto, M., Wells, J.M., Takebe, T., and Zorn, A.M. (2022). Directed differentiation of human pluripotent stem cells into diverse organ-specific mesenchyme of the digestive and respiratory systems. Nat. Protoc. 17, 2699–2719. 10.1038/s41596-022-00733-3.

47. Yu, Q., Kilik, U., Holloway, E.M., Tsai, Y.-H., Harmel, C., Wu, A., Wu, J.H., Czerwinski, M., Childs, C.J., He, Z., et al. (2021). Charting human development using a multi-endodermal organ atlas and organoid models. Cell 184, 3281–3298.e22. 10.1016/j.cell.2021.04.028.

48. Nowicki-Osuch, K., Zhuang, L., Cheung, T.S., Black, E.L., Masqué-Soler, N., Devonshire, G., Redmond, A.M., Freeman, A., Di Pietro, M., Pilonis, N., et al. (2023). Single-Cell RNA Sequencing Unifies Developmental Programs of Esophageal and Gastric Intestinal Metaplasia. Cancer Discov. 13, 1346–1363. 10.1158/2159-8290.CD-22-0824.

49. Nowicki-Osuch, K., Zhuang, L., Jammula, S., Bleaney, C.W., Mahbubani, K.T., Devonshire, G., Katz-Summercorn, A., Eling, N., Wilbrey-Clark, A., Madissoon, E., et al. (2021). Molecular phenotyping reveals the identity of Barrett’s esophagus and its malignant transition. Science 373, 760–767. 10.1126/science.abd1449.

50. Zhang, X., McGrath, P.S., Salomone, J., Rahal, M., McCauley, H.A., Schweitzer, J., Kovall, R., Gebelein, B., and Wells, J.M. (2019). A Comprehensive Structure-Function Study of Neurogenin3 Disease-Causing Alleles during Human Pancreas and Intestinal Organoid Development. Dev. Cell 50, 367–380.e7. 10.1016/j.devcel.2019.05.017.

51. Poling, H.M., Noël, T., Singh, A., Fisher, G.W., Thorner, K., Chaturvedi, P., Nattamai, K., Srivastava, K., Batie, M.R., Hausfeld, T., et al. (2026). Large-scale and innervated functional human gut tissues for transplantation via transient spheroid confinement. Nat. Biomed. Eng. 10, 2077–2093. 10.1038/s41551-026-01688-6.

52. Findlay, J.M., Middleton, M.R., and Tomlinson, I. (2016). Genetic susceptibility to Barrett’s oesophagus: Lessons from early studies. United Eur. Gastroenterol. J. 4, 485–492. 10.1177/2050640615611018.

53. Gharahkhani, P., Fitzgerald, R.C., Vaughan, T.L., Palles, C., Gockel, I., Tomlinson, I., Buas, M.F., May, A., Gerges, C., Anders, M., et al. (2016). Genome-wide association studies in oesophageal adenocarcinoma and Barrett’s oesophagus: a large-scale meta-analysis. Lancet Oncol. 17, 1363–1373. 10.1016/S1470-2045(16)30240-6.

54. Chen, J., Ali, M.W., Yan, L., Dighe, S.G., Dai, J.Y., Vaughan, T.L., Casey, G., and Buas, M.F. (2022). Prioritization and functional analysis of GWAS risk loci for Barrett’s esophagus and esophageal adenocarcinoma. Hum. Mol. Genet. 31, 410–422. 10.1093/hmg/ddab259.

55. Sanchez, J.G., Rankin, S., Paul, E., McCauley, H.A., Kechele, D.O., Enriquez, J.R., Jones, N.-H., Greeley, S.A.W., Letourneau-Freiberg, L., Zorn, A.M., et al. (2024). RFX6 regulates human intestinal patterning and function upstream of PDX1. Development 151, dev202529. 10.1242/dev.202529.

56. Kapoor, H., Agrawal, D.K., and Mittal, S.K. (2015). Barrett’s esophagus: recent insights into pathogenesis and cellular ontogeny. Transl. Res. 166, 28–40. 10.1016/j.trsl.2015.01.009.

57. Souza, R.F., and Spechler, S.J. (2022). Mechanisms and pathophysiology of Barrett oesophagus. Nat. Rev. Gastroenterol. Hepatol. 19, 605–620. 10.1038/s41575-022-00622-w.

58. Singh, H. (2021). Hybrid Stomach-Intestinal Chromatin States Underlie Human Barrett’s Metaplasia. 161.

59. Hyland, P.L., Hu, N., Rotunno, M., Su, H., Wang, C., Wang, L., Pfeiffer, R.M., Gherman, B., Giffen, C., Dykes, C., et al. (2014). Global changes in gene expression of Barrett’s esophagus compared to normal squamous esophagus and gastric cardia tissues. PloS One 9, e93219. 10.1371/journal.pone.0093219.

60. Badgery, H., Chong, L., Iich, E., Huang, Q., Georgy, S.R., Wang, D.H., and Read, M. Recent insights into the biology of Barrett’s esophagus. Ann N Acad Sci.

61. Huo, X., Zhang, H.Y., Zhang, X.I., Lynch, J.P., Strauch, E.D., Wang, J., Melton, S.D., Genta, R.M., Wang, D.H., Spechler, S.J., et al. (2010). Acid and Bile Salt–Induced CDX2 Expression Differs in Esophageal Squamous Cells From Patients With and Without Barrett’s Esophagus. Gastroenterology 139, 194–203.e1. 10.1053/j.gastro.2010.03.035.

62. Jiang, M., Li, H., Zhang, Y., Yang, Y., Lu, R., Liu, K., Lin, S., Lan, X., Wang, H., Wu, H., et al. (2017). Transitional basal cells at the squamous–columnar junction generate Barrett’s oesophagus. Nature 550, 529–533. 10.1038/nature24269.

63. Maslenkina, K., Mikhaleva, L., Naumenko, M., Vandysheva, R., Gushchin, M., Atiakshin, D., Buchwalow, I., and Tiemann, M. (2023). Signaling Pathways in the Pathogenesis of Barrett’s Esophagus and Esophageal Adenocarcinoma. Int J Mol Sci.

64. Salimian, K.J. The path(ology) from reflux oesophagitis to Barrett oesophagus to oesophageal adenocarcinoma.

65. Souza, R.F., Krishnan, K., and Spechler, S.J. (2008). Acid, Bile, and CDX: the ABCs of making Barrett’s metaplasia. 295.

66. Zhang, Q. (2019). Acidic Bile Salts Induce Epithelial to Mesenchymal Transition via VEGF Signaling in Non-Neoplastic Barrett’s Cells. 156.

67. Lee, S.-H., Contreras Panta, E.W., Gibbs, D., Won, Y., Min, J., Zhang, C., Roland, J.T., Hong, S.-H., Sohn, Y., Krystofiak, E., et al. (2023). Apposition of Fibroblasts With Metaplastic Gastric Cells Promotes Dysplastic Transition. Gastroenterology 165, 374–390. 10.1053/j.gastro.2023.04.038.

68. Jang, B., Lee, S.-H., Dovirak, I., Kim, H., Srivastava, S., Teh, M., Yeoh, K.-G., So, J.B., Tsao, S.K.K., Khor, C.J., et al. (2024). CEACAM5 and TROP2 define metaplastic and dysplastic transitions in human antral gastric precancerous lesions and tumors. Gastric Cancer 27, 263–274. 10.1007/s10120-023-01458-2.

69. Lin, M.-L., Hickey, J.W., Passman, A., Carlotti, E., Devkumar, S., Derwa, Y.H., ChinAleong, J., Hackett, R.J., Evans, J., Sangwan, V., et al. (2025). Alterations of the composition and spatial organization of the microenvironment following non-dysplastic Barrett’s esophagus through progression to cancer. Preprint at bioRxiv: The Preprint Server for Biology, 10.1101/2025.06.09.657642.

70. Owen, R.P., White, M.J., Severson, D.T., Braden, B., Bailey, A., Goldin, R., Wang, L.M., Ruiz-Puig, C., Maynard, N.D., Green, A., et al. (2018). Single cell RNA-seq reveals profound transcriptional similarity between Barrett’s oesophagus and oesophageal submucosal glands. Nat. Commun. 9, 4261. 10.1038/s41467-018-06796-9.

71. Huang, K.K., Ma, H., Chong, R.H.H., Uchihara, T., Lian, B.S.X., Zhu, F., Sheng, T., Srivastava, S., Tay, S.T., Sundar, R., et al. (2023). Spatiotemporal genomic profiling of intestinal metaplasia reveals clonal dynamics of gastric cancer progression. Cancer Cell 41, 2019–2037.e8. 10.1016/j.ccell.2023.10.004.

72. Langfelder, P., and Horvath, S. (2008). WGCNA: an R package for weighted correlation network analysis. BMC Bioinformatics 9, 559. 10.1186/1471-2105-9-559.

73. He, J., Huang, Z., Xiong, C., Huang, Z., Yan, H., Sun, B., Liu, X., Cao, Y., Chen, X., Li, H., et al. (2026). Specific bile acids can elicit the type-I interferon response through the cGAS-STING pathway. Cell Commun. Signal. CCS. 10.1186/s12964-026-03036-2.

74. Feagins, L.A., Zhang, H.Y., Zhang, X., Hormi-Carver, K., Thomas, T., Terada, L.S., Spechler, S.J., and Souza, R.F. (2008). Mechanisms of oxidant production in esophageal squamous cell and Barrett’s cell lines. Am. J. Physiol. Gastrointest. Liver Physiol. 294, G411–417. 10.1152/ajpgi.00373.2007.

75. Badia-I-Mompel, P., Vélez Santiago, J., Braunger, J., Geiss, C., Dimitrov, D., Müller-Dott, S., Taus, P., Dugourd, A., Holland, C.H., Ramirez Flores, R.O., et al. (2022). decoupleR: ensemble of computational methods to infer biological activities from omics data. Bioinforma. Adv. 2, vbac016. 10.1093/bioadv/vbac016.

76. Souza, R.F. (2017). Reflux esophagitis and its role in the pathogenesis of Barrett’s metaplasia. J. Gastroenterol. 52, 767–776. 10.1007/s00535-017-1342-1.

77. Huo, X., Zhang, X., Yu, C., Zhang, Q., Cheng, E., Wang, D.H., Pham, T.H., Spechler, S.J., and Souza, R.F. (2014). In oesophageal squamous cells exposed to acidic bile salt medium, omeprazole inhibits IL-8 expression through effects on nuclear factor-κB and activator protein-1. Gut 63, 1042–1052. 10.1136/gutjnl-2013-305533.

78. Huo, X., Zhang, X., Yu, C., Cheng, E., Zhang, Q., Dunbar, K.B., Pham, T.H., Lynch, J.P., Wang, D.H., Bresalier, R.S., et al. (2018). Aspirin prevents NF-κB activation and CDX2 expression stimulated by acid and bile salts in oesophageal squamous cells of patients with Barrett’s oesophagus. Gut 67, 606–615. 10.1136/gutjnl-2016-313584.

79. Zhang, H.Y., Zhang, Q., Zhang, X., Yu, C., Huo, X., Cheng, E., Wang, D.H., Spechler, S.J., and Souza, R.F. (2011). Cancer-related inflammation and Barrett’s carcinogenesis: interleukin-6 and STAT3 mediate apoptotic resistance in transformed Barrett’s cells. Am. J. Physiol. Gastrointest. Liver Physiol. 300, G454–460. 10.1152/ajpgi.00458.2010.

80. Yu, C., Huo, X., Agoston, A.T., Zhang, X., Theiss, A.L., Cheng, E., Zhang, Q., Zaika, A., Pham, T.H., Wang, D.H., et al. (2015). Mitochondrial STAT3 contributes to transformation of Barrett’s epithelial cells that express oncogenic Ras in a p53-independent fashion. Am. J. Physiol. Gastrointest. Liver Physiol. 309, G146–161. 10.1152/ajpgi.00462.2014.

81. Dvorak, K., Chavarria, M., Payne, C.M., Ramsey, L., Crowley-Weber, C., Dvorakova, B., Dvorak, B., Bernstein, H., Holubec, H., Sampliner, R.E., et al. (2007). Activation of the interleukin-6/STAT3 antiapoptotic pathway in esophageal cells by bile acids and low pH: relevance to barrett’s esophagus. Clin. Cancer Res. Off. J. Am. Assoc. Cancer Res. 13, 5305–5313. 10.1158/1078-0432.CCR-07-0483.

82. Keenan, A.B., Torre, D., Lachmann, A., Leong, A.K., Wojciechowicz, M.L., Utti, V., Jagodnik, K.M., Kropiwnicki, E., Wang, Z., and Ma’ayan, A. (2019). ChEA3: transcription factor enrichment analysis by orthogonal omics integration. Nucleic Acids Res. 47, W212–W224. 10.1093/nar/gkz446.

83. Sen, G.L., Boxer, L.D., Webster, D.E., Bussat, R.T., Qu, K., Zarnegar, B.J., Johnston, D., Siprashvili, Z., and Khavari, P.A. (2012). ZNF750 is a p63 target gene that induces KLF4 to drive terminal epidermal differentiation. Dev. Cell 22, 669–677. 10.1016/j.devcel.2011.12.001.

84. Liu, Y., Chen, Y., Batzorig, U., Li, J., Fernández-Méndez, C., Mahapatra, S., Li, F., Sam, S., Dokoshi, T., Hong, S.-P., et al. (2024). The transcription regulators ZNF750 and LSD1/KDM1A dampen inflammation on the skin’s surface by silencing pattern recognition receptors. Immunity 57, 2296–2309.e5. 10.1016/j.immuni.2024.09.002.

85. Poling, H.M., Wu, D., Brown, N., Baker, M., Hausfeld, T.A., Huynh, N., Chaffron, S., Dunn, J.C.Y., Hogan, S.P., Wells, J.M., et al. (2018). Mechanically induced development and maturation of human intestinal organoids in vivo. Nat. Biomed. Eng. 2, 429–442. 10.1038/s41551-018-0243-9.

86. Rankin, S.A., Han, L., McCracken, K.W., Kenny, A.P., Anglin, C.T., Grigg, E.A., Crawford, C.M., Wells, J.M., Shannon, J.M., and Zorn, A.M. (2016). A Retinoic Acid-Hedgehog Cascade Coordinates Mesoderm-Inducing Signals and Endoderm Competence during Lung Specification. Cell Rep. 16, 66–78. 10.1016/j.celrep.2016.05.060.

87. Kosoff, R.E., Gardiner, K.L., Merlo, L.M.F., Pavlov, K., Rustgi, A.K., and Maley, C.C. (2012). Development and characterization of an organotypic model of Barrett’s esophagus. J. Cell. Physiol. 227, 2654–2659. 10.1002/jcp.23007.

88. Garman, K.S., Orlando, R.C., and Chen, X. (2012). Review: Experimental models for Barrett’s esophagus and esophageal adenocarcinoma. Am. J. Physiol. Gastrointest. Liver Physiol. 302, G1231–1243. 10.1152/ajpgi.00509.2011.

89. Mangalaparthi, K.K., Patel, K., Khan, A.A., Nair, B., Kumar, R.V., Prasad, T.S.K., Sidransky, D., Chatterjee, A., Pandey, A., and Gowda, H. (2023). Molecular Characterization of Esophageal Squamous Cell Carcinoma Using Quantitative Proteomics. Cancers 15, 3302. 10.3390/cancers15133302.

90. Warnecke-Eberz, U., Plum, P., Schweinsberg, V., Drebber, U., Bruns, C.J., Müller, D.T., Hölscher, A.H., and Bollschweiler, E. (2020). Neoadjuvant chemoradiation changes podoplanin expression in esophageal cancer patients. World J. Gastroenterol. 26, 3236–3248. 10.3748/wjg.v26.i23.3236.

91. Chuang, W.-Y., Yeh, C.-J., Chao, Y.-K., Liu, Y.-H., Chang, Y.-S., Tseng, C.-K., Chang, H.-K., Wan, Y.-L., and Hsueh, C. (2014). Concordant podoplanin expression in cancer-associated fibroblasts and tumor cells is an adverse prognostic factor in esophageal squamous cell carcinoma. Int. J. Clin. Exp. Pathol. 7, 4847–4856.

92. Shindo, K., Aishima, S., Ohuchida, K., Fujiwara, K., Fujino, M., Mizuuchi, Y., Hattori, M., Mizumoto, K., Tanaka, M., and Oda, Y. (2013). Podoplanin expression in cancer-associated fibroblasts enhances tumor progression of invasive ductal carcinoma of the pancreas. Mol. Cancer 12, 168. 10.1186/1476-4598-12-168.

93. Ono, S., Ishii, G., Nagai, K., Takuwa, T., Yoshida, J., Nishimura, M., Hishida, T., Aokage, K., Fujii, S., Ikeda, N., et al. (2013). Podoplanin-positive cancer-associated fibroblasts could have prognostic value independent of cancer cell phenotype in stage I lung squamous cell carcinoma: usefulness of combining analysis of both cancer cell phenotype and cancer-associated fibroblast phenotype. Chest 143, 963–970. 10.1378/chest.12-0913.

94. Li, Y., Ma, Z., Li, W., Xu, X., Shen, P., Zhang, S.-E., Cheng, B., and Xia, J. (2023). PDPN+ CAFs facilitate the motility of OSCC cells by inhibiting ferroptosis via transferring exosomal lncRNA FTX. Cell Death Dis. 14, 759. 10.1038/s41419-023-06280-3.

95. Jian, M., Yang, Z., Tang, Y., Jiang, F., Cai, L., Liu, A., Hu, J., Wang, X., Liu, S., Zhao, D., et al. (2025). PDPN+ cancer-associated fibroblasts correlate with the neoadjuvant immunotherapy response in gastric cancer. APL Bioeng. 9, 036115. 10.1063/5.0250475.

96. Tsukamoto, S., Kodama, T., Nishio, M., Shigeoka, M., Itoh, T., Yokozaki, H., and Koma, Y.-I. (2024). Podoplanin Expression in Early-Stage Colorectal Cancer-Associated Fibroblasts and Its Utility as a Diagnostic Marker for Colorectal Lesions. Cells 13, 1682. 10.3390/cells13201682.

97. Tominaga, K., Kechele, D.O., Sanchez, J.G., Vales, S., Jurickova, I., Roman, L., Asai, A., Enriquez, J.R., McCauley, H.A., Kishimoto, K., et al. (2025). Deriving Human Intestinal Organoids with Functional Tissue-Resident Macrophages All From Pluripotent Stem Cells. Cell. Mol. Gastroenterol. Hepatol. 19, 101444. 10.1016/j.jcmgh.2024.101444.

98. Workman, M.J., Mahe, M.M., Trisno, S., Poling, H.M., Watson, C.L., Sundaram, N., Chang, C.-F., Schiesser, J., Aubert, P., Stanley, E.G., et al. (2017). Engineered human pluripotent-stem-cell-derived intestinal tissues with a functional enteric nervous system. Nat. Med. 23, 49–59. 10.1038/nm.4233.

99. Múnera, J.O., Kechele, D.O., Bouffi, C., Qu, N., Jing, R., Maity, P., Enriquez, J.R., Han, L., Campbell, I., Mahe, M.M., et al. (2023). Development of functional resident macrophages in human pluripotent stem cell-derived colonic organoids and human fetal colon. Cell Stem Cell 30, 1434–1451.e9. 10.1016/j.stem.2023.10.002.

