## Supplementary Information for "Modeling Barrett’s metaplasia in human pluripotent stem cell-derived epithelial-mesenchymal esophageal rafts"

### SUPPLEMENTAL INFORMATION

#### Methods

- **KEY RESOURCE TABLE**

| REAGENT or RESOURCE | SOURCE | IDENTIFIER |
|---|---|---|
| **Antibodies** | | |
| Rat anti-SOX2 | Thermo Fisher Scientific | Cat#14-9811-82; RRID: AB_11219471 |
| Goat anti-SOX2 | R&D Systems | Cat#AF2018; RRID: AB_355110 |
| Rabbit anti-P63-alpha | Cell Signaling Technology | Cat#13109; RRID: AB_2637091 |
| Rabbit anti-p63 | Santa Cruz Biotechnology | Cat#sc-8343; RRID: AB_653763 |
| Rabbit anti-P63 | Sigma-Aldrich | Cat#HPA006288; RRID: AB_1080334 |
| Mouse anti-E-cadherin (CDH1) | BD bioscience | Cat#610182; RRID: AB_397581 |
| Goat anti-E-Cadherin (CDH1) | R&D Systems | Cat#AF648; RRID: AB_355504 |
| Rabbit anti-Cytokeratin 13 | Abcam | Cat#ab925521; RRID: AB_2134681 |
| Rabbit anti-Cytokeratin 15 | Abcam | Cat#ab52816; RRID: AB_869863 |
| Mouse anti-Cytokeratin 15 | Santa Cruz Biotechnology | Cat#sc-47697; RRID: AB_627847 |
| Chicken anti-Keratin 5 | BioLegend | Cat#905904; RRID: AB_2721743 |
| Rabbit anti-Cytokeratin 5 | Proteintech | Cat#28506-1-AP; RRID: AB_2881159 |
| Guina Pig anti-Keratin 5 | progen | Cat#GP-CK5; RRID: AB_2920679 |
| Mouse anti-Cytokeratin 4 | Abcam | Cat#ab9004; RRID: AB_306932 |
| Rabbit anti-Involucrin | Abcam | Cat#ab27495; RRID: AB_470995 |
| Rabbit anti-COL17A1 | Atlas Antibodies | Cat#HPA043673; RRID: B_10960893 |
| rabbit anti-MKi67 | Abcam | Cat#ab833; RRID: AB_306483 |
| Rabbit anti-SLPI | Sigma-Aldrich | Cat#HPA027774; RRID: AB_10602405 |
| mouse anti-Cytokeratin 7 | Millipore | Cat#MAB3226; RRID: AB_2134453 |
| rabbit anti-Cytokeratin 7 | Proteintech | Cat#15539-1-AP; RRID: AB_2249769 |
| Goat anti-Cornulin (CRNN) | R&D Systems | Cat#AF3607; RRID: AB_2085498 |
| Rabbit anti-PDPN | Sigma-Aldrich | Cat#HPA007534; RRID: AB_1857718 |
| Goat anti-TROP-2 | R&D Systems | Cat#AF650; RRID: AB_2205667 |
| Rabbit anti-beta-catenin | Santa Cruz Biotechnology | Cat#sc-7199; RRID: AB_634603 |

| | | |
|---|---|---|
| Goat anti-SOX17 | R&D Systems | Cat#AF1924; RRID: AB_355060 |
| Mouse anti-FOXA2 | Novous | Cat#H00003170-M01; RRID: AB_538933 |
| Goat anti-FOXF1 | R&D Systems | Cat#AF4798; RRID: AB_2105588 |
| Rabbit anti-Brachyury (D2Z3J) | Cell Signaling Technology | Cat#81694; RRID: AB_2799983 |
| Mouse anti-NKX6_1 | DSHB | Cat#F55A12; RRID: AB_532379 |
| Mouse anti-NKX6_1 | DSHB | Cat#F55A10; RRID: AB_532378 |
| Rabbit anti-Desmin | Atlas Antibodies | Cat#HPA018803; RRID: AB_1847616 |
| Goat anti-Desmin | Santa Cruz Biotechnology | Cat#sc-7559; RRID: AB_639081 |
| Mouse Anti-actin, alpha-smooth muscle (ACTA2) | Sigma-Aldrich | Cat#A5228; RRID: AB_262054 |
| Mouse anti-Vimentin | Santa Cruz Biotechnology | Cat#sc-373717; RRID: AB_10917747 |
| Rabbit anti-CLDN18 | Atlas Antibodies | Cat#HPA018446; RRID: AB_2669866 |
| Mouse anti-Mucin 6 | Santa Cruz Biotechnology | Cat#sc-33668; RRID: AB_627976 |
| Mouse anti-Mucin 5AC | Abcam | Cat#ab3649; RRID: AB_2146844 |
| Rabbit anti-CDH17 | Atlas Antibodies | Cat#HPA023616; RRID: AB_1845895 |
| Mouse anti-CDH17 | R&D Systems | Cat#MAB1032; RRID: AB_2077388 |
| Rabbit anti-CDX2 | Cell Marque | Cat#235R-16; RRID: AB_1516801 |
| Mouse anti-CDX2 | BioGenex | Cat#AM392; RRID: AB_2650531 |
| Rabbit anti-CDX1 | Novous | Cat#NBP2-98125V; RRID: AB_3489909 |
| Goat anti-PDX1 | Abcam | Cat#ab47383; RRID: AB_2162359 |
| Goat anti-PDX1 | R&D Systems | Cat#AF2419; RRID: AB_355257 |
| Goat anti-HNF4a | Santa Cruz Biotechnology | Cat#sc-6556; RRID: AB_2117025 |
| Mouse anti-CEACAM5 | ABclonal | Cat#A18131; RRID: AB_2861922 |
| Goat anti-Villin | Santa Cruz Biotechnology | Cat#sc-7672; RRID: AB_2215973 |
| Rabbit anti-MUC2 | Abcam | Cat#ab134119; RRID: AB_2889298 |
| Rabbit anti-PGC | Atlas Antibodies | Cat#HPA031717; RRID: AB_10670130 |
| Mouse anti-ATP4B | Thermo Fisher Scientific | Cat#MA3-923; RRID: AB_2227726 |
| Mouse anti-Pepsinogen I (PGA3) | Abcam | Cat#ab31466; RRID: AB_777197 |
| Rabbit anti-GATA4 | Santa Cruz Biotechnology | Cat#sc-9053; RRID: AB_2247396 |
| Donkey anti-Rabbit IgG (H+L) Alexa Fluor 488 conjugated | Molecular Probed | Cat#A-21206; RRID: AB_2535792 |

| | | |
|---|---|---|
| Donkey anti-Rabbit IgG (H+L) Alexa Fluor 568 conjugated | Thermo Fisher Scientific | Cat#A10042; RRID: AB_2534017 |
| Donkey anti-Rabbit IgG (H+L) Alexa Flour 647-AffiniPure | Jackson ImmunoResearch Labs | Cat#711-605-152; RRID: AB_2492288 |
| Donkey anti-Rabbit IgG (H+L) Alexa Fluor 647 conjugated | Molecular Probed | Cat#A-31573; RRID: AB_2536183 |
| Donkey anti-Mouse IgG (H+L) Alexa Fluor 488 conjugated | Molecular Probed | Cat#A-21202; RRID: AB_141607 |
| Donkey anti-Mouse IgG (H+L) Alexa Fluor 568 conjugated | Thermo Fisher Scientific | Cat#A10037; RRID: AB_11180865 |
| Donkey anti-Mouse IgG (H+L) Alexa Fluor 647 conjugated | Molecular Probed | Cat#A-31571; RRID: AB_162542 |
| Donkey anti-Goat IgG (H+L) Alexa Fluor 488 conjugated | Molecular Probed | Cat#A-11055; RRID: AB_2534102 |
| Donkey anti-Goat IgG (H+L) Alexa Fluor 568 conjugated | Molecular Probed | Cat#A-11057; RRID: AB_142581 |
| Donkey anti-Goat IgG (H+L) Cross-Adsorbed Alexa Fluor 647 conjugated | Thermo Fisher Scientific | Cat#A-21447; RRID: AB_2535864 |
| Donkey antiChicken IgY (H+L) AffiniPure Alexa Flour 488 | Jackson ImmunoResearch Labs | Cat#703-545-155; RRID: AB_2340375 |
| Donkey anti-Chicken IgY (H+L) Highly Cross Alexa Fluor 647 conjugated | Thermo Fisher Scientific | Cat#A78952; RRID: AB_2921074 |
| Donkey anti-Rat IgG (H+L) Alexa Fluor 647-AffiniPure | Jackson ImmunoResearch Labs | Cat#712-605-153; RRID: AB_2340694 |
| Donkey anti-Rat IgG (H+L) Highy Cross-Adsorbed Alexa Fluor 488 | Thermo Fisher Scientific | Cat#A-21208; RRID: AB_2535794 |
| Donkey anti-Rat IgG (H+L) Highy Cross-Adsorbed Alexa Fluor 568 | Thermo Fisher Scientific | Cat#A78946; RRID: AB_2910653 |
| Donkey anti-Rat IgG (H+L) Highy Cross-Adsorbed Alexa Fluor 647 | Thermo Fisher Scientific | Cat#A78947; RRID: AB_2910635 |
| Donkey anti-Goat IgG H&L Alexa Flour 405 | Abcam | Cat#ab175664; RRID: AB_2313502 |
| DyLight Donkey anti-Mouse IgG (H+L) AffiniPure-405 | Jackson ImmunoResearch Labs | Cat#715-476-151; RRID: AB_2632572 |
| DyLight Donkey anti-Rabbit IgG (H+L) AffiniPure-405 | Jackson ImmunoResearch Labs | Cat#711-476-152; RRID: AB_2632566 |
| Donkey anti-Guinea Pig IgG (H+L) Alexa Flour 488-AffiniPure | Jackson ImmunoResearch Labs | Cat#706-545-148; RRID: AB_2340472 |
| Donkey anti-Guinea Pig IgG (H+L) Cy3-AffiniPure | Jackson ImmunoResearch Labs | Cat#706-165-148; RRID: AB_2340460 |
| Donkey anti-Guinea Pig IgG (H+L) Alexa Flor 647-AffiniPure | Jackson ImmunoResearch Labs | Cat#706-605-148; RRID: AB_2340476 |
| DAPI | Sigma-Aldrich | Cat#D9542 |
| **Chemicals, Peptides, and Recombinant Proteins** | | |
| 2-mercaptoethanol | Thermo Fisher Scientific | 21985023 |

| | | |
| --- | --- | --- |
| Accutase | Thermo Fisher Scientific | A11105-01 |
| Advanced DMEM/F12 | Thermo Fisher Scientific | 12-634-010 |
| B27 supplement w/o Vitamin A (50x) [1x] | Thermo Fisher Scientific | 12587-010 |
| Bovine serum albumin (BSA) | VWR | 10842-772 |
| Cell Recovery Solution | Corning | 354253 |
| Defined fetal bovine serum (dFBS) | Hyclone | SH30070.02 |
| Dimethyl sulfoxide (DMSO) | Sigma Aldrich | D8418 |
| Dispase | Thermo Fisher Scientific | 17105-041 |
| 0.25% Trypsin-EDTA | Thermo Fisher Scientific | 25200056 |
| DMEM:F12 | Thermo Fisher Scientific | 11320033 |
| Defined fetal bovine serum (dFBS) | Hyclone | SH30070.02 |
| Fluoromount-G Mounting Medium | Southern Biotech | 0100-01 |
| HEPES Buffer (pH 7.4) | Thermo Fisher Scientific | 15630080 |
| L-glutamine (100x) | Thermo Fisher Scientific | 25030-081 |
| Matrigel - hESC-qualified | BD Biosciences | 354277 |
| mTeSR1 | Stem Cell Technologies | 5850 |
| N2 Supplement (100x) | Thermo Fisher Scientific | 17502-048 |
| B27 supplement w/o Vitamin A (50x) | Thermo Fisher Scientific | 12587-010 |
| Non-essential Amino Acids (100x) | Thermo Fisher Scientific | 11140050 |
| Normal donkey serum | Jackson ImmunoResearch Laboratories | 017-000-121 |
| Paraformaldehyde 4% | Thermo Fisher Scientific | J19943.K2 |
| Penicillin Streptomycin (100x) | Thermo Fisher Scientific | 15140-122 |
| Phosphate Buffered Saline (PBS), pH 7.4 | Thermo Fisher Scientific | 10010049 |
| Recombinant Human Activin A | Shenandoah | 800-01 |
| Recombinant human BMP4 | BioTechne | 314-BP |
| Recombinant human EGF | Biotechne | 236-EG |
| Recombinant human FGF4 | Biotechne | 7460-F4 |
| Recombinant human NOGGIN | BioTechne | 7460-F4 |
| Recombinant human WNT3A protein | R&D Systems | 5036-WN |
| Recombinant human FGF10 | R&D Systems | 345-FG |
| Retinoic acid | Sigma Aldrich | R2625 |
| CultureOne supplement (100x) | Thermo Fisher Scientific | A3320201 |
| DMH-1 | StemCell Technologies | 73634 |

| | | |
|---|---|---|
| A-83-01 | StemCell Technologies | 72022 |
| RPMI 1640 Medium | Invitrogen | 11875119 |
| Triton X-100 | Sigma-Aldrich | T8787 |
| TrypLE Select Enzyme | Thermo Fisher Scientific | 12563029 |
| Y-27632 dihydrochloride | Tocris | 1254 |
| Taurocholic Acid | EMD Millipore | 580217 |
| Deoxycholic Acid | Sigma-Aldrich | 30960 |
| Glycocholic Acid | EMD Millipore | 360512 |
| Keratinocyte-SFM (1X) | Thermo Fisher Scientific | 17005042 |
| mFreSR | StemCell Technologies | 05855 |
| Human Collagen Type IV | Sigma-Aldrich | C5533 |
| Hydrochloric acid, 6N | Thermo Fisher Scientific | AC423795001 |
| Acetic Acid, Glacial | Thermo Fisher Scientific | BP1185-500 |
| **Critical Commercial Assays** | | |
| NucleoSpin RNA | Macherey-Nagel | 740955 |
| PowerUp SYBR Green Master Mix | Thermo Fisher Scientific | A25743 |
| SuperScript VILO cDNA Synthesis Kit | Thermo Fisher Scientific | 11754250 |
| **Deposited Data** | | |
| HEOR scRNA-seq | This Paper | Available upon acceptance |
| HEOR Barrett’s Bulk RNA-seq | This Paper | Available upon acceptance |
| Reference scRNA-seq data –<br>Human adult esophagus atlas | Karol-Norwicki *et al*., 2023 | EGAD00001010074<br>GSE134520<br>GSE125970<br>GSE183904 |
| **Biological Samples** | | |
| Human Fetal Esophagus, 22 weeks post conception | CCHMC Integrated Pathology Facility, Discover Together Biobank | N/A |
| Human Adult Healthy Esophagus Biopsies | CCHMC integrated Pathology Core, approved IRB | N/A |
| RFX6 comp-het patient’s Esophagus Biopsies | CCHMC integrated Pathology Core, approved IRB | N/A |
| **Experimental Models: Cell Lines** | | |
| Human: H1 ES cells | CCHMC Pluripotent Stem Cell Facility / WiCell Research Institute | NIH hESC-10-0043, RRID: CVCL_9771 |
| Human: iPSC 115_3 | CCHMC Pluripotent Stem Cell Facility / Munera *et al.,* 2023 | RRID: CVCL_C1U9 |

| | | |
|---|---|---|
| Human: iPSC 392_3 | CCHMC Pluripotent Stem Cell Facility | N/A |
| Human: iPSC 54_1 | CCHMC Pluripotent Stem Cell Facility / Watson *et al.,* 2014 | N/A |
| Human: iPSC 95b_1 (RFX6 comp-het patient) | CCHMC Pluripotent Stem Cell Facility / Sanchez *et al.,* 2024 | N/A |
| Human: iPSC 95b_7 (RFX6 CRISPR corrected) | CCHMC Pluripotent Stem Cell Facility / Sanchez *et al.,* 2024 | N/A |
| **Oligonucleotides** | | |
| RT-PCR Primer Sequences | Integrated DNA Technologies (IDT) /<br>See Table S6 | N/A |
| **Software and Algorithms** | | |
| Nextflow | | v22.10.4 |
| Cufflinks | Trapnell et al., 2012 | v2.2.1 |
| bedtools Intersect intervals | Quinlan AR Bioinformatics 2010 | Galaxy v2.31.1 |
| deeptools computeMatrix, plotHeatmap, plotProfile | RamÃrez F Nucleic Acids Reseach 2016 | |
| Debian Linux 64-bit “Wheezy” | | v7.10 |
| FastQC | | v0.10.1 |
| ImageJ | NIH | doi:10.1038/nmeth.2089 |
| NIS Elements | Nikon | N/A |
| R | | v4.4.0 |
| R Studio | | v1.2.5033 and v1.4.1717 |
| Seurat | Butler *et al.*, 2018 | v5.3.0 |
| DiffBind | Ross-Innes CS et al. Nature 2012 | v3.16.0 |
| CellRanger | 10x Genomics | v3.0.2 |
| DESeq2 | | v1.46.0 |
| edgeR | | v4.4.2 |
| Rsamtools | | v2.22.0 |
| ggplot2 | | v3.5.2 |
| profileplyr | | v1.22.0 |
| IGV | | v2.17.4 |
| Prism 10 | GraphPad Software | V10.4.1 |
| Venny | Oliveros, J.C. (2007-2015) https://bioinfogp.cnb.csic.es/tools/venny/index.html | v2.1 |
| Adobe Photoshop 2026 | Adobe Inc. | |
| Copilot | Microsoft | GPT-4 |
| **Others** | | |

| | | |
| --- | --- | --- |
| Nunc 6-well plate | Thermo Fisher Scientific | 140675 |
| Falcon 24-well plate | Corning | 353504 |
| 100mm plate | CellTreat | 229620 |
| 12mm Transwell 0.4µm pores, Polycarbonate membrane | Corning | 3401 |
| µ-slide 8 well high | Ibidi | 80806 |
| Superfrost Plus microscope slides | Thermo Fisher Scientific | 12-550-15 |
| 24x50 mm Rectangular #1.5 Cover Glass | Corning | 2980-245 |

### EXPERIMENTAL MODEL AND STUDY PARTICIPANT DETAILS

#### Human ESC/iPSC lines and Maintenance

Human embryonic stem cells (hESC) line H1 (WA-01) was purchased from WiCell (NIH approval number NIHhESC-10-0043, RRID:CVCL_9771), H1 cells were robustly quality controlled biobank, maintained by the Pluripotent Stem Cell Facility (PSCF) (RRID:SCR_022634) at Cincinnati Children’s Hospital Medical Center (CCHMC) and data for this bank was previously published[108]. iPSC lines 54_1, 392_2, 263_10 and 115_3 (RRID:CVCL_C1U9) were all generated and obtained from the PSCF and approved by institutional review board (IRB) at CCHMC. All hPSC lines were analyzed for pluripotency and the absence of karyotypic abnormalities and mycoplasma contamination by the PSCF. Mycoplasma testing was also done monthly when cells lines were used for differentiation. All cells were used for differentiation within 10 passages of thawing.

All hPSC were maintained in an undifferentiated state as colonies in feeder-free condition, on human-ES-cell-qualified Matrigel (BD bioscience) and maintained at 37°C with 5% CO2 with daily replacement of mTeSR1 media (STEMCELL Technologies). Cells were routinely passaged every 4 days with Dispase (STEMCELL Technologies) after confluency of about 80-90% was reached.

#### RFX6 patient information and recruitment

A female patient with childhood onset monogenic diabetes with confirmed compound heterozygous mutation in RFX6 (p.Arg347Lysfs18, p.Gln875) was identified via routine clinical testing. The study protocol conformed to the ethical guidelines of the 1975 Declaration of Helsinki and was approved by the IRB of CCHMC. Written informed consent was obtained from the patient’s parents. She was born small for gestational age, with duodenal atresia, annular pancreas and malrotation requiring surgical correction at birth. She continued to experience dysphagia and was diagnosed with esophageal strictures requiring serial dilation procedures every few years. Childhood onset diabetes was diagnosed at 8 years of age.

##### Human esophagus fetal tissue

Archival Human fetal tissues were from autopsies of naturally occurring miscarriages and stored at the Discover Together Biobank at Cincinnati Children’s Research Foundation. Pathology samples were processed using Tissue-Tek VIP 6 AI and embedded on the Tissue-Tek TEC 6. The samples provided by the Integrated Pathology Research Facility (IPRF) (RRID:SCR_022637) at CCHMC were then sections at 5μm for H&E staining with the Ventana HE600 platform. Immunofluorescent staining was done as described for ERC sections.

#### METHOD DETAILS

##### CRISPR/Cas9 Correction

CRISPR/Cas9 was used to correct the mutation in the paternal allele in the Rfx6 patient iPSC line. This was performed by Transgenic Animal and Genome Editing Facility (RRID:SCR_022642) and PSCF at CCHMC. The guide RNA used was ACATAAAAATTGGGAACAGT. A phosphonothioate single-stranded DNA donor oligo (T*A*A*TGCATTTTTTAACAATGAAGCATTTAACACATAGCCTTCTTTGTAGCTTATTAGCAGACATAAGAAATTTTGCTAAgAAcTGGGAgCAaTGGGTTGTTTCATCCTTGGAAAACTTGCCAG*A*A*G) was designed to include the nucleotide insertion according to published methods[109]. The iPSCs were reverse transfected with plasmid and donor oligos using TranIT-LT1 (Mirus). Green fluorescence-activated cell sorting and replated in

Matrigel. Single clones were manually excised for genotyping, expansion, and cryopreservation. Correctly targeted clones were identified by polymerase chain reaction (PCR), enzyme digestion, and Sanger sequencing.

- **Differentiation of hPSC human esophageal organotypic raft (HEOR) cultures**

We utilized slightly modified previously published protocols to generate HEORs[26,27]. For HEOR culture generation, confluent hPSC cultures were treated with Accutase to resuspend as single cells in mTeSR1 with ROCK inhibitor Y-27632 (10 μM; Tocris) and plated onto a Matrigel-coated 6-well dish (Nunc) at 1x106 cells/well. To direct the differentiation into definitive endoderm (DE), the hPSCs were exposed to Activin A (100 ng/ml) and BMP4 (50 ng/ml) in RPMI 1640 media (Life Technologies). For the following two days, were exposed to only Activin A (100 ng/ml) in RPMI 1640 media containing increasing concentrations (0.2% and 2.0%, respectfully) of defined fetal bovine serum (dFBS; HyClone). To then pattern DE into dorsal anterior foregut endoderm, cells were treated with FGF4 (500 ng/ml, R&D systems), NOG (200 ng/ml), and WNT3a () for 3 days, with media changed daily, in RPMI 1640 with 2% dFBS. RA (2 μM) was added on the third day of FGF4/NOG treatment, without additional WNT3a. To continue differentiation into the esophageal lineage media was replaced to Advanced DMEM/F12 supplemented with B27 supplement (1X), N2 supplement (1X), HEPES (13 mM), L-Glutamine (2 mM), penicillin-streptomycin (1X), EGF (100 ng/mL), NOG (200 ng/ml), FGF10 (50 ng/mL). CultureOne supplement (1X, Gibco) was added to the media from day 1 to day 9 of differentiation, to eliminate neuronal contamination. To increase the contribution of mesenchyme progenitors in the cultures, cells were treated with Accutase at day 9, to resuspend as single cell and replated on 10cm plates, approximately at 2x106 cells/plate, that were coated with 1.5ug/cm^2 Type IV Collagen from human placenta (Sigma-Aldrich) in 0.25% acetic acid, and cultured in Keratinocyte SFM media (1X, Gibco) supplemented with 10ng/mL EGF, 30ug/mL bovine pituitary extract (supplied by manufacture), Pen/Strep (1X) and ROCKi for 5 days, changing the media every other day. Once cells reach confluency, cells were treated with 0.25% Trypsin-EDTA to resuspend as single cells in Advanced DMEM/F12 supplemented with B27 supplement (1X), N2 supplement (1X), HEPES (13 mM), L-Glutamine (2 mM), penicillin-streptomycin

(1X), EGF (100 ng/mL), ROCKi, A-83-10, DMH-1. Cells were culture on cell inserts at 150,000 cells/wells. The bottom compartment media lacked ROCKi, A-83-01 and DMH-1. Media was changed daily for 5 days in both top and bottom compartment before top compartment media was removed and air-liquid-interface was initiated. Bottom compartment media was changed daily until initiation of treatment or culture collection for analysis.

- **Differentiation of hPSC into human esophageal lineage monolayers for monolayer analysis**

For analysis of human esophageal lineage generation at monolayer stages, confluent hPSC cultures were treated with Accutase to resuspend as single cells in mTeSR1 with ROCK inhibitor Y-27632 (10 µM; Tocris) and plated onto a Matrigel-coated 24-well plate (Nunc) and μ-Slide 8 Well High (ibidi) at approximately $2.5x10^5$ cells/well and 9x104 cells/well, respectively. Direct differentiation followed same protocol described for ERC differentiation above. At day 9 of differentiation cells were either treated with Accutase, resuspend as single cell and replated on 24-well plate and μ-Slide 8 Well High at approximately $2.5x10^5$ cells/well and 9x104 cells/well, respectively, that were coated with 1.5ug/$cm^2$ Type IV Collagen from human placenta (Sigma-Aldrich) in 0.25% acetic acid, and cultured in Keratinocyte SFM media (1X, Gibco) supplemented with 10ng/mL EGF, 30ug/mL bovine pituitary extract (supplied by manufacture), Pen/Strep (1:100) and ROCKi for 5 days, changing the media every other day or were maintained in Advanced DMEM/F12 supplemented with B27 supplement (1X), N2 supplement (1X), HEPES (13 mM), L-Glutamine (2 mM), penicillin-streptomycin (1X), EGF (100 ng/mL) and FGF10() for additional 4 days to complete analysis of monolayer stages of esophageal differentiations. Cells were either collected for RNA extraction from 24-well or fixed in 4% paraformaldehyde in the μ-Slide at 3, 6, 9, 13 (Matrigel-coated) and 14 (Type 4 Collagen-coated) day of differentiation for analysis of the monolayer stages of the differentiation protocol.

- **Gastroesophageal reflux injury model in HEOR**

To model how gastroesophageal reflux acid exposure can lead to Barrett’s esophagus in HEOR, raft cultures were cultured for 2 weeks at air-liquid-interface before chronic acidic exposure was initiated. Any excessive media was removed from top compartment and 500uL of treatment or control media, at 37C, was added to top compartment. cultures were than cultured with treatment for 10 minutes in the incubator before media was removed from top compartment and cultures were maintained in the incubator till next treatment. Cultures were treated daily for 1, 2 and 3 weeks, before removed from incubator and either fixed for immunostaining or dissociated for RNA extraction. Treatment media was PBS titrated to pH4 with the addition of 3 bile salts: Taurocholic acid (EMD Millipore, 580217), Deoxycholic acid (Sigma-Aldrich, 30960) and Glycocholic acid (EMD Millipore, 360512), at the concentration of 50uM per salt. Control media was PBS at neutral pH (7).

- **Tissue processing for immunohistochemistry and immunofluorescent analysis**

Cell monolayers were washed with 1x phosphate-buffered saline (PBS), fixed with 4% paraformaldehyde (PFA) at room temperature (RT) for 15 min, washed, and stored in PBS at 4°C. in vitro HEOR were washed with PBS, fixed in 4% PFA at 4°C overnight, washed, and then placed in 70% ethanol at 4°C overnight for downstream paraffin processing. Samples were processed using Tissue-Tek VIP 6 AI and embedded on the Tissue-Tek TEC 6 by the IPRF at CCHMC. Samples were serially sectioned at a thickness of 7-8µm onto Superfrost Plus glass slides (Fisherbrand). Paraffin slides were stored at RT. H&E staining was performed by the IPRF with the Ventana HE600 platform.

For immunofluorescent analysis, monolayer cultures were permeabilizing in PBS with 0.5% triton (PBST) before blocked in PBST with 5% BSA for 30min in RT. Primary antibodies were diluted in blocking solution and applied at 200μL/well for 1hr (dilution listed in antibody list below), washed 3 times in PBST treated with fluorescent conjugated secondary antibody, diluted in blocking solution at 1:500, for 1hr at RT, protected from light. Cultures were than washed 3 times in PBS at RT, protected from light, before being mounted using ibidi mounting medium. Cultures were stored at 4°C in the dark until confocal microscopy imaging.

HEOR paraffin sections were rehydrated in Xylene-Ethanol series before antigen retrieval was done in citrate buffer. Sections were then permeabilizing in PBST, blocked in PBST with 5% normal donkey serum, stained with primary antibody in humid chamber overnight at 4°C. sections were than washed 3x in PBST and treated with fluorescent conjugated secondary antibody, diluted in blocking solution at 1:500, for 1hr at RT, protected from light. Cultures were than washed 3 times in PBS at RT, protected from light, before being mounted using Fluoromount-G mounting medium (SouthernBiotech) and kept at RT, protected from light, until analyzed by confocal microscopy.

- **RNA extraction, cDNA production and qPCR analysis**

RNA was extracted from either monolayer culture in 24-well or from HEOR using NucleoSpin RNA extraction kit (Macharey-Nagel) and reserve transcribed into cDNA using Superscript VILO (Invitrogen) according to manufacturer’s instruction. qPCR primers were designed using NCBI PrimerBlast or by Harvard PrimerBank database (add citation). Primer sequences are listed in the table below. qPCR was performed using Quantitect SYBR Green PCR kit (QIAGEN) and a QuantStudio 5 Flex RT PCR system (Applied Biosystems). Relative expression was determined using the Delta Cycle method and normalized to PPIA (Cyclophilin A). In each experiment at least 2 samples were collected for each timepoint/condition, samples were run at duplicates and average CT was used for quantification. For RNA-seq, RNA was collected in triplicate per condition.

- **Bulk RNA sequencing**

Libraries were generated using the Illumina Stranded mRNA Prep Ligation Kit (Illumina, 20040534), by the Integrated Genomics and Microbiome Sequencing Facility (RRID:SCR_022630) at CCHMC. The concentrations were measured using the Qubit dsDNA HS assay. The size of the libraries for each sample was measured using the Agilent HS DNA chip. Samples were sequenced on an Illumina NovaSeq X, 10B flow cell, 200 cycle sequencing to provide ~100bp paired-end reads.

- **Bulk RNA-seq analysis**

Fastq files were processed to generate count tables using the nf-core RNA-seq pipeline (v3.13.2). This trimmed fastq files, and aligned/quantified files using STAR and salmon. *DESeq2:* Differential gene expression was performed using DESeq2. Raw counts and associated metadata were imported. All samples were used to generate a DESeq object with design “~Condition” and with the control condition as the baseline and each timepoint (1 week, 2 weeks and 3 weeks of bile acid treatment) as the conditions tested against control. Each pairwise comparison was then examined and significantly differentially expressed genes were considered those with adjusted p-value <0.1. PCA was run based on all differentially expressed genes identified across all conditions using DESeq2.

*WGCNA:* WGCNA analysis was performed on DESeq2-normalized counts above the $75^{th}$ percentile cutoff for variance, resulting in 15,689 genes considered. Soft thresholding power was calculated for the data (12) and a signed network with a minModuleSize of 50 was used. Modules with a Module-trait relationship of an absolute value >0.5 and a p-value<0.1 were considered for further analysis.

*decoupleR:* The progeny model was used for signaling pathways and the collectri model for TF activity. For scoring activities on counts, log1p normalization was performed on the matrix prior to running runmlm (singals) or runulm (TFs) functions. For calculating enrichment over control, the ‘stat’ output from DESeq2 comparisons was used as input. All genes were considered.

*ChEA3:* Differentially expressed genes identified by DESeq2 analysis were input to the ChEA3 web tool (https://maayanlab.cloud/chea3/). The MeanRank output was then used to generate plots using ggplot after integrating information regarding the foldchanges of the target genes.

Heatmaps were generated using pheatmap and scaled (z-scored) by row[110,111]. Barplots were generated with ggplot2. Gene ontology analysis was performed using clusterProfiler on upregulated or downregulated genes using the ‘enrichGO’ command and setting the ‘universe’ (background list) to all expressed genes in the HEOR bulk RNA-seq. Semantic simplification was run on the significant terms using the ‘simplify’ command in clusterProfiler[112].

- **HEOR dissociation for single cell RNA-sequencing**

HEOR were washed with cold HBSS (ThermoFisher Scientific, 14175079) and finely minced using scalpel. Minced rafts were enzymatically dissociated with 0.25% Trypsin-EDTA (Thermo Fisher Sceintific, 25200056) at 37C for 15 minutes, with additional dissociation steps in Accutase, before being filtered through 40μm strainer and resuspended in sequencing buffer.

- **Single cell Library preparation, RNA-sequencing and analysis**

Single-cell RNA preparation and sequencing was performed by the Integrated Genomics and Microbiome Sequencing Facility at CCHMC. Briefly, RNA from freshly dissociated viable single cells were isolated using Chromium Next-GEM Single Cell 3’ Reagent Kits v3.1 (Dual Index) chemistry (10x Genomics) loading 16,000 cells to achieve an estimated recovery rate of 10,000 with a multiplet rate of 7.6%. Library preparation was done in accordance to 10x Genomics’ instructions. Samples were pooled and run on the NovaSeq X Plus Sequencer, 10B flow cell using the following sequencing parameters: R1: 28 cycles, i7: 10 cycles, i5: 10 cycles, R2: 90 cycles. Raw fastq files were aligned to hg38 genome using 10x Genomics CellRanger (v6.1.2) and samtools (v1.8.0). Filtered matrix, features and barcodes, were opened in R Studio (v4.4.0) and Seurat objects were made using standard Seurat (v5.3.0) pipeline requiring 3 and 200 minimum cells and features, respectively. Low-quality cells were filtered based on nFeatures_RNA between 200-8000, nCounts > 2000, and mitochondrial percent < 20. Data was then normalized using standard NormalizeData and variable features were identified using vst selection method for nfeatures = 2000. The objects were scored based on known cell cycle genes to identify S, G2/M, G1/G0 phases. Data was scaled regressing out mitochondrial and cell cycle signatures. Following scaling, data principal components were identified using RunPCA and then cells were grouped and visualized using FindNeighbors for 30 dimensions, FindClusters and RunUMAP functions in Seurat. Resolution of FindClusters was adjusted based on biologically relevant number of clusters. Individual samples were merged together into one object, were re-ran for NormalizeData, FindVariableFeatures, ScaleData, and RunPCA, FindNeighbors, FindClusters, and RunUMAP. Good cluster overlap and minimal batch effects were observed between replicates. For both individual and merged objects, count tables of metadata were used to determine cell proportions, FindAllMarkers with min.pct = 0.25 and logfc.threshold = 0.25 was used to determine cluster or sample enriched genes which was subsequently used for manual cluster annotations and genes of interest were visualized using FeaturePlot and/or DotPlot functions using ggplot2 (v3.5.2) package. FeaturePlots were ordered and min.cutoff = q5 and max.cutoff = q95. DotPlot colors gradients were colored using RColorBrewer (v1.1-2) package with n=4.

Using either human fetal esophageal epithelial atlas[60], fetal endodermal tissue atlas[62], or an adult gastroesophageal atlas[63], we utilized the LabelTransfer functions in Seurat to transfer the fetal/adult annotations (Celltypes, Age, or Tissue metadata) onto the HEOR datasets. Layers were joined and datasets were subsetted for common features present in both atlases RNA counts tables. Reference anchors were identified using FindTransferAnchors function using 1:30 dimensions and PCA reduction and predictions were transferred onto query HEOR dataset. Alternatively, following subsetting for common features, we utilized the reference atlas, downsampled to 1000 cells, to train a randomforest (v4.7-1.2) classifier using the Ranger (v0.17.0) package. The randomforest had num.trees = 1000 and importance = “permutation”. A confusion matrix was generated using caret package (v7.0-1) from the randomforest predictions with a similarity score 0-1, with 1 being the most similar.

- **Microscopy**

A Nikon NiE upright microscope was used to collect bright field images of H&E-stained sections, using a 20X NA 0.75 objective with a Nikon DS10 color camera. Large images were taken to capture entire cross-sections of rafts and were stitched by the microscope NiS element software.

Immunofluorescent-stained sections were captured in Nikon A1 inverted laser scanning confocal microscopy as well as Nikon AXR confocal microscope with spatial array detector (Galvano mode), with a 20X, 20X water immersion, 40X water immersion and 60X water immersion objectives. Monolayer immunofluorescent images were taken with the AXR confocal microscope with 40X water immersion objective. 5 multi-points z-stack images were taken from each well. All brightfield and immunofluorescent images were acquired on microscopes in the Bio-Imaging and Analysis Facility (RRID:SCR_022628) at CCHMC.

#### QUANTIFICATION AND STATISTICAL ANALYSIS

##### Statistics

Data are represented as the mean +/- standard error of the mean (SEM). Significance was determined using appropriate tests in Graph Pad Prism (described in figure legends), with $P>0.05$ not significant, *$P<0.05$, *$P<0.01$, ***$P<0.001$. Experiments were repeated at least 3 times (N indicated in figure legend, unless indicated otherwise), with each experiment having 2 to 3 biological replicates per condition.

##### Image processing and analysis

Quantification of monolayer images, as well as Barrett’s esophagus expression area, were done using General analysis 3 (NiS Element analysis software) on raw data images.

For image presentation images were slightly processed in Adobe Photoshop and image pseudo colors were changes and color intensity was modified to improve visibility. All image analysis and quantification were done on raw data prior to any image processing and raw data images were saved. Monolayer images present maximum intensity projection of the z-stack.

- # RESOURCE AVAILABILITY

- ## Data and code availability

  - Bulk RNA-seq and scRNA-seq datasets generated in this study will be publically available in NCBI’s Gene Expression Omnibus upon publication in peer-reviewed journal.
  - All bulk and scRNA-seq analyses were performed in R using previously generated codes listed in the key resource table. This paper does not report original code.
  - Additional information, images, and scripts for further analysis are available upon request.

#### Supplementary Tables

**Table S1:** Differentially Expressed Genes (DEG) from scRNAseq HEOR analysis

**Table S2:** Differentially Expressed Genes (DEG) from bulk RNA BE HEOR

**Table S3:** Weighted Gene Co-expression Network Analysis (WGCNA) from bulk RNA BE HEOR

**Table S4:** decoupleR analysis (Biological pathways and transcription factors) from bulk RNA BE HEOR

**Table S5:** ChIP-X Enrichment Analysis 3 (ChEA3)- transcription factor enrichment analysis from bulk RNA BE HEOR

**Table S6:** Primer list

### Supplementary Figures

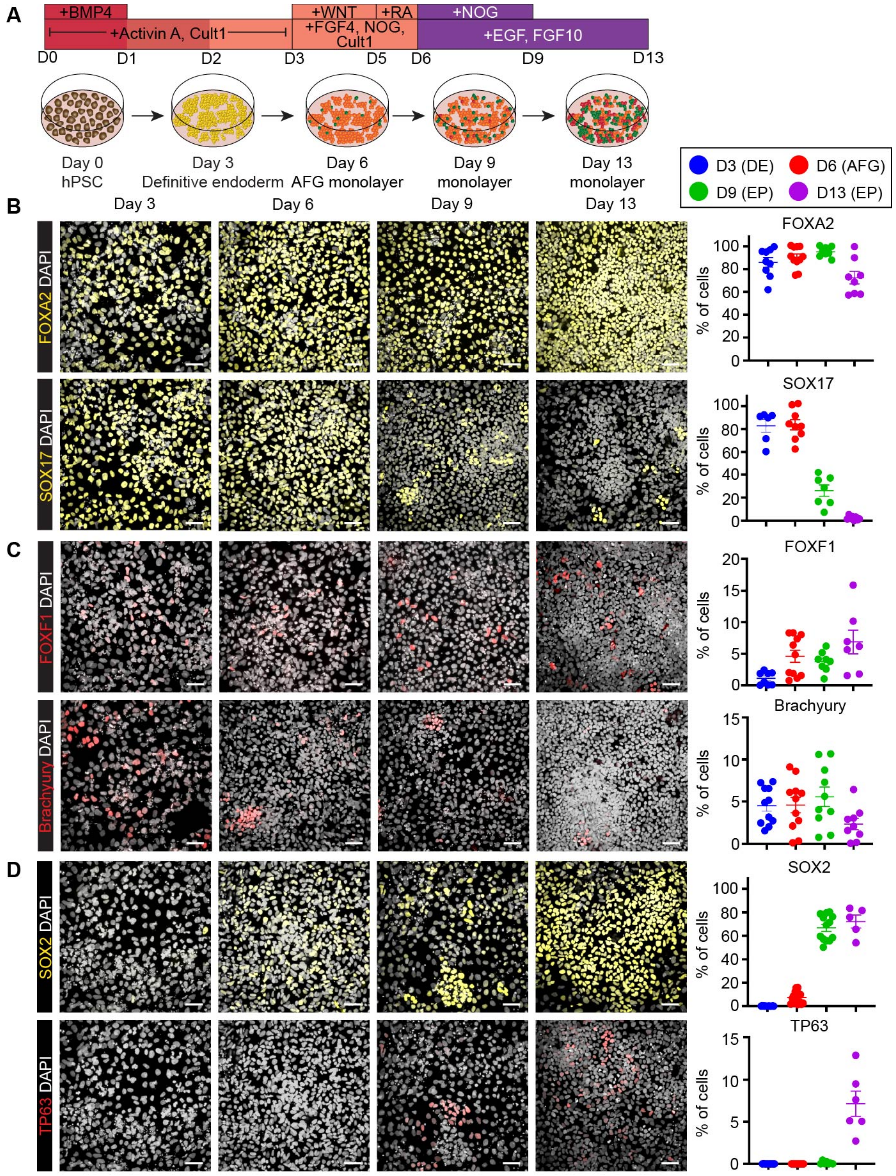


**Supplementary Figure 1. iPSC differentiation into esophageal lineage give rise to a small population of mesenchyme progenitors. A.** Protocol for the directed differentiation of hESC into esophageal progenitors (based on HEO protocol- Trisno *et al.* 2018). **B.** Representative IF images of endoderm markers- FOXA2 and SOX17, at 3, 6, 9 and 13 days of differentiation. Percentage of total cells quantified to the right. **C.** Representative IF images of mesoderm markers- FOXF1 and Brachyury, at 3, 6, 9 and 13 days of differentiation. Percentage of total cells quantified to the right. **D.** Representative IF images of esophagus markers- SOX2 and TP63 at 3, 6, 9 and 13 days of differentiation. Percentage of total cells quantified to the right. Images represent maximum intensity projections of z-stacks. DE- definitive endoderm, AFG- anterior foregut, EP- esophagus progenitors. Scale bars: 50μm. Data presented in graphs presented as mean ± SEM, N=4.

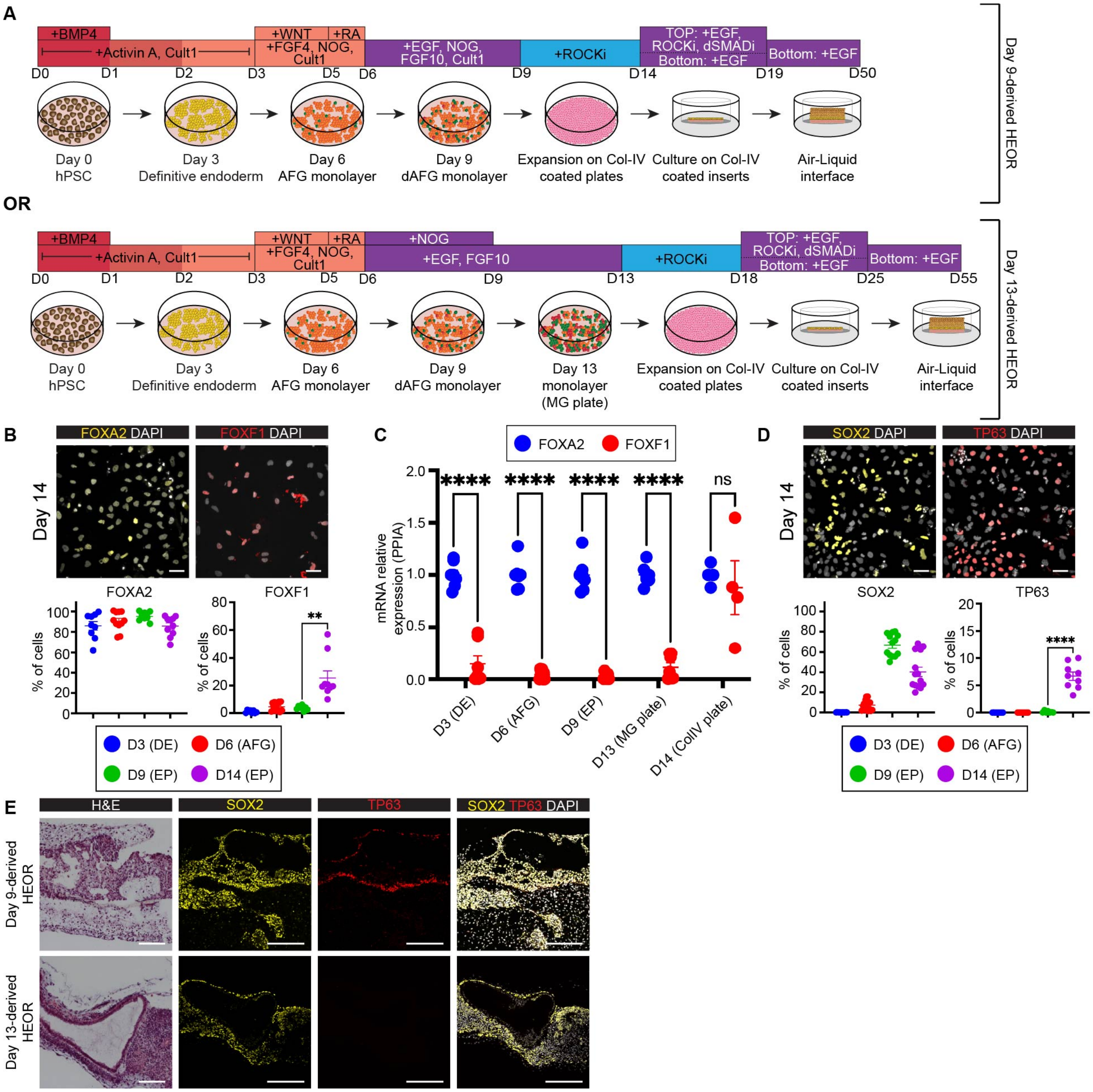


**Supplementary Figure 2. Expansion of day 9 progenitors on Collagen IV coated plates allow for the generation of esophageal raft cultures with expansion of mesenchyme population. A.** Continued differentiation of day 9 (top) and day 13 (bottom) monolayers into esophageal raft cultures, through a step of mesenchyme progenitor expansion, on Collagen IV coated plates (days 9-14 and days 13-18, respectively). **B.** Representative IF images of FOXA2 and FOXF1 after 5 days of mesenchyme expansion (day 14) on Collagen IV coated plates. Percentage of total cells quantified on the bottom. **C.** Comparison of relative transcript expression of FOXA2 and FOXF1 at various differentiation stages. **D.** Representative IF images of SOX2 and TP63 after 5 days of mesenchyme expansion (day 14) on Collagen IV coated plates. Percentage of total cells quantified on the bottom. **E.** Representative H&E and IF images of Day 9-derived cultures (top) compared to day 13-derived cultures (bottom). Images at B and D represent maximum intensity projections of z-stacks. DE- definitive endoderm, AFG- anterior foregut, EP- esophagus progenitors, MG- Matrigel, ColIV- Collagen IV. Scale bars: B and D, - 50μm, E- 100μm. Data in Graphs presented as mean ± SEM. Statistical significance was assessed by Student’s t-test. ns- nonsignificant, **$P<0.01$, ****$P<0.0001$, $N=3$.

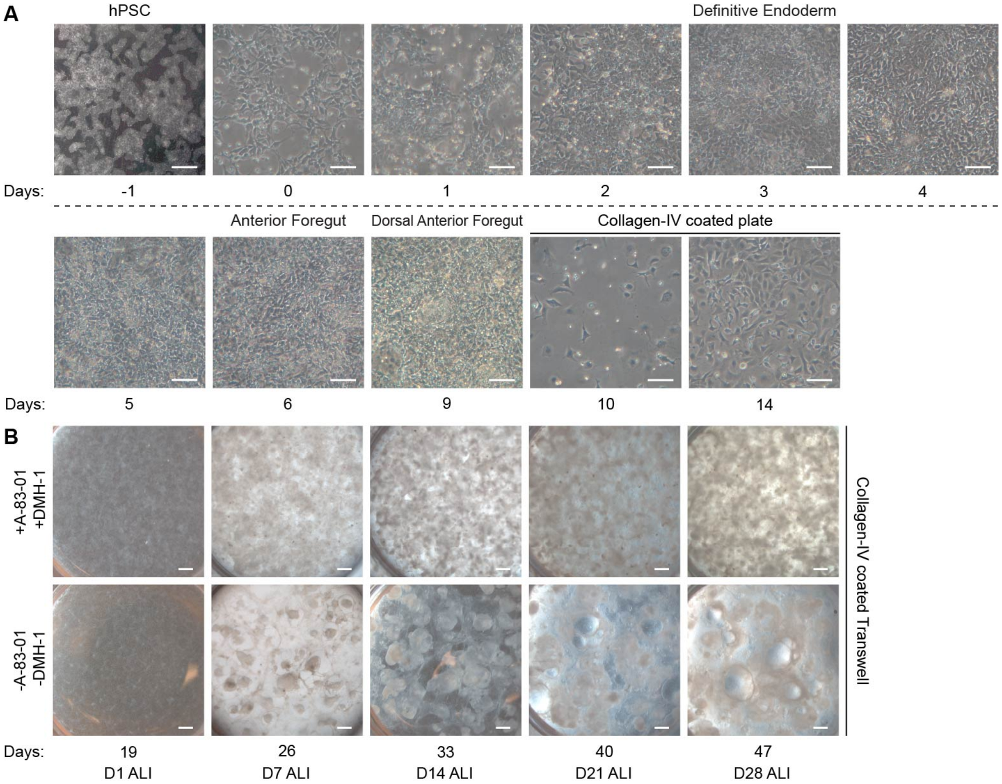


**Supplementary Figure 3. Dual SMAD inhibition is necessary for HEOR differentiation. A.** Representative brightfield images of cultures at various monolayer differentiation stages. **B.** Representative brightfield images of cultures on Collagen IV coated transwells, with (top) and without (bottom) dual SMAD inhibition (DMH-1, A-83-01) in the first 5 days (days 14-19), before ALI initiation. Scale bars: A- 100μm, B- 500μm, N=3.

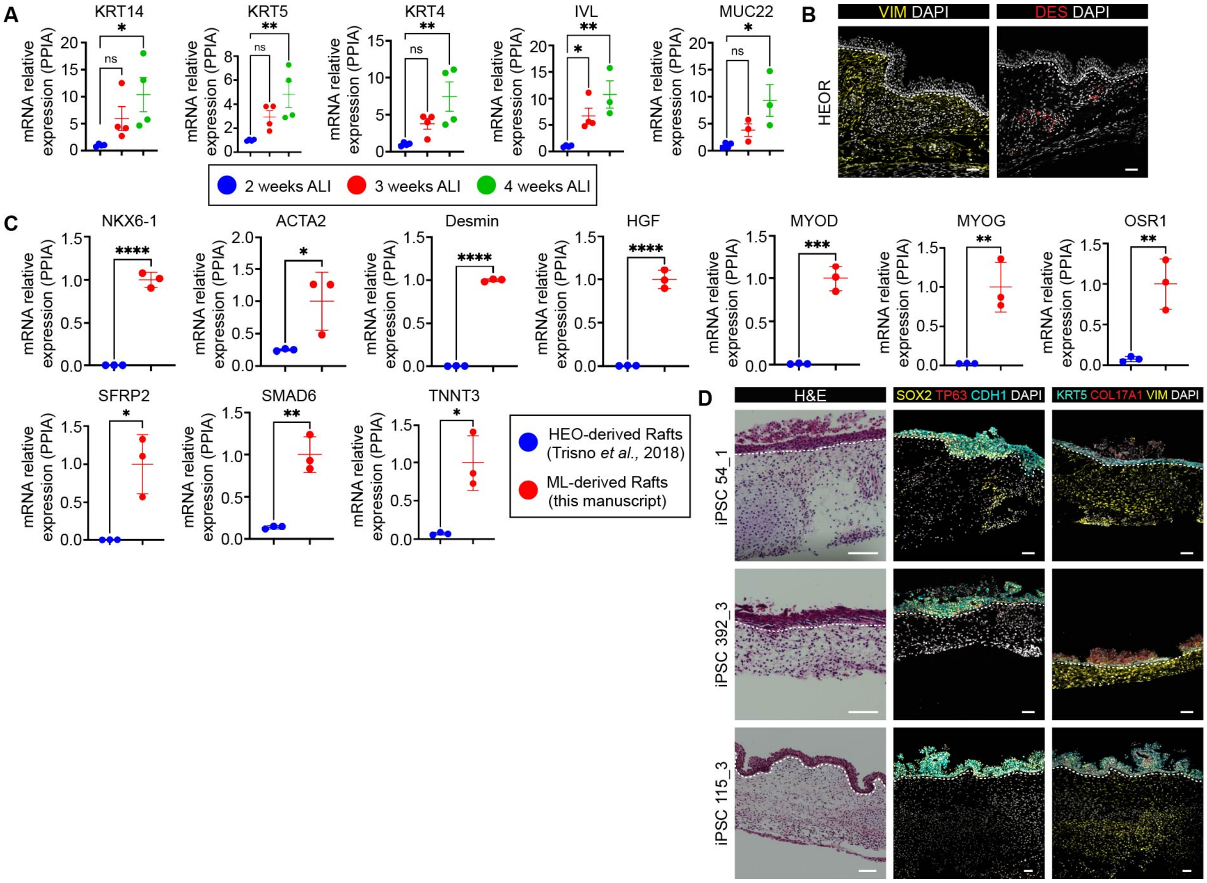


**Supplementary Figure 4. HEORs express stratified epithelial and mesenchymal markers when derived from multiple iPSC cell lines.** **A.** Relative transcript expression (normalized to PPIA), over culture time (2-, 3- and 4-weeks ALI), of esophagus epithelial markers (basal and suprabasal). **B.** Representative IF images of mesenchyme marker Vimentin (VIM) and muscle marker Desmin, in HEOR cultures. **C.** Relative transcript expression (normalized to PPIA) of various mesenchyme markers in HEORs (ML-derived) compared to expression levels in raft cultures derived from human esophageal organoids lacking mesenchyme (HEO-derived, Trisno *et al.* 2018). **D.** Representative H&E and IF images of HEORs differentiated from 3 various iPSCs lines- iPSC 54_1, iPSC 392_3 and iPSC 115_3. Scale bars: IF images- 50μm, H&E in E- 100μm. Data at A and C are presented as mean ± SEM, statistical significance was assessed by one-way ANOVA (B) and Student’s T-test (D), *$P<0.05$, **$P<0.01$, ***$P<0.001$, ****$P<0.0001$, $N=3$.

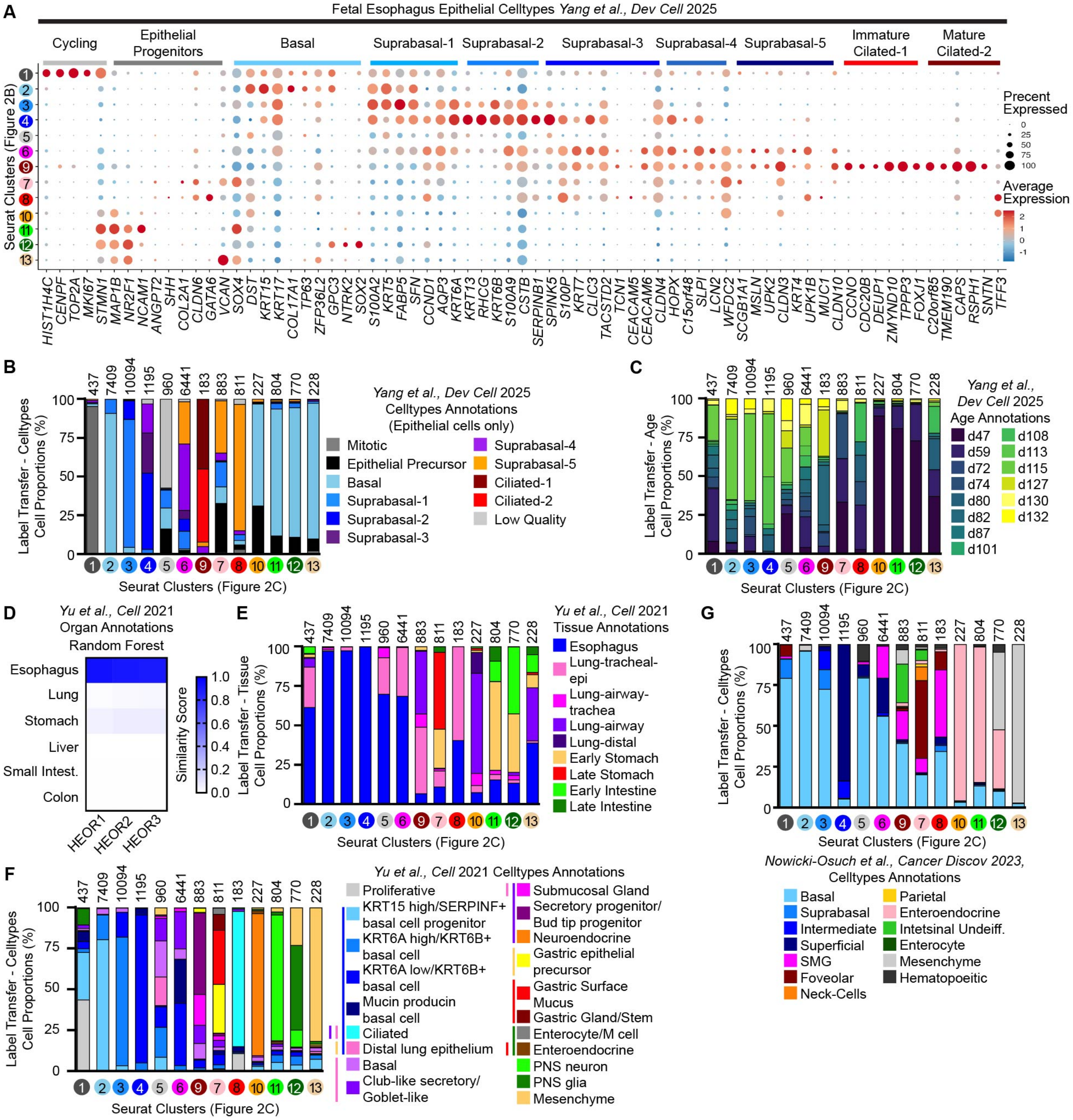


**Supplementary Figure 5. scRNA-seq analysis verify esophageal identity and cluster identification. A-C.** Label transfer of markers expression profile (**A**), cell type annotations (**B**) and age annotations (**C**) identified in esophagus fetal atlas (Yang *et al.* 2025) across HEOR clusters (identified if Figure 2C). **D and E.** Organ and tissue annotations of HEOR dataset with fetal multi-organ atlas (Yu *et al.* 2021) showing organ (**D**) and tissue (**E**) label transfer and cell proportions across HEOR clusters. **F.** Cell type annotations of clusters identified in Yu *et al.* across HEOR clusters. Colored lines along the graph legend refer to tissue annotations in E. **G.** Cell type annotations of clusters identified in adult esophagus atlas (Nowicki-Osuch *et al.* 2023) across HEOR clusters.

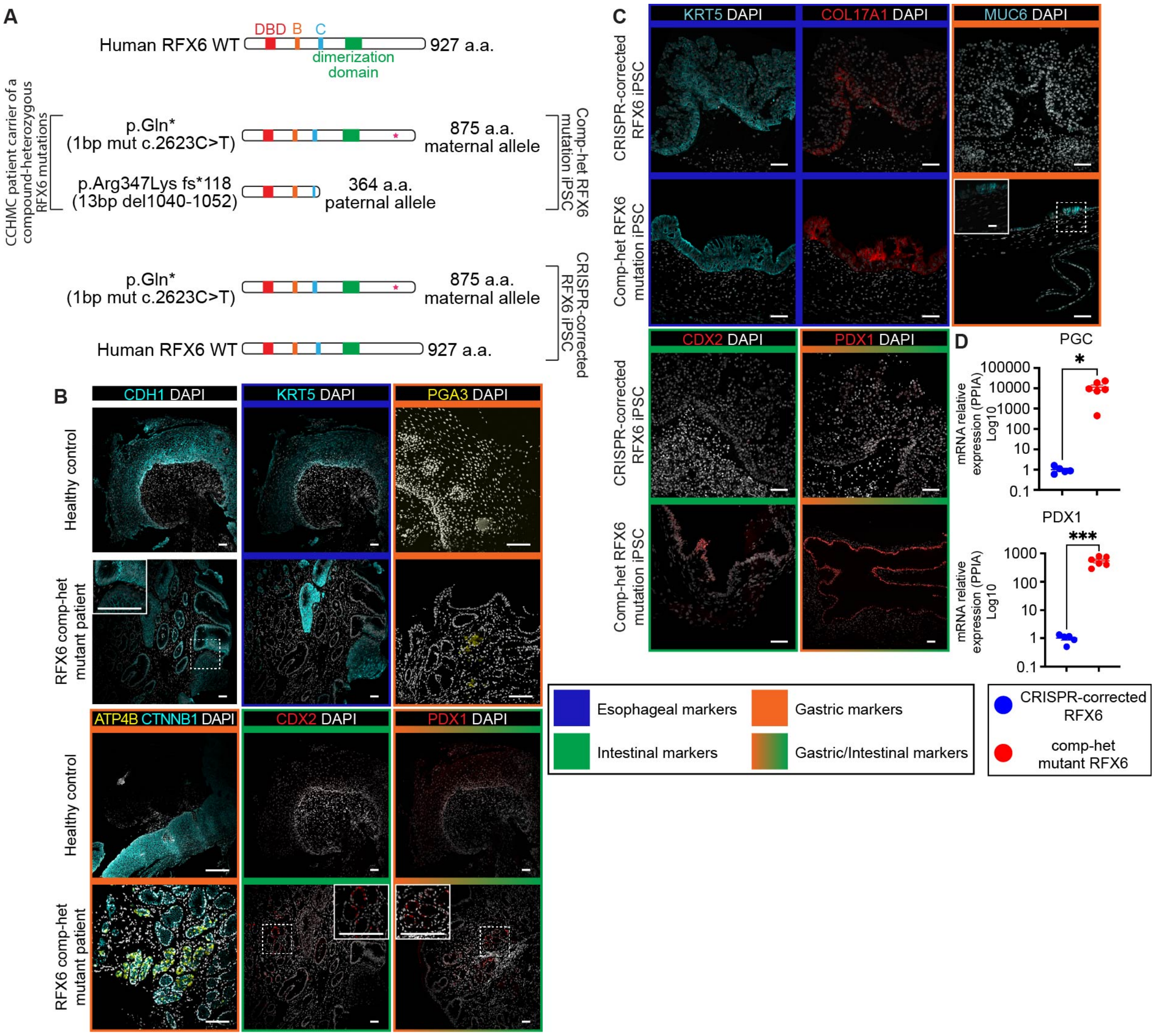



**Supplementary Figure 6. RFX6 compound-heterozygous mutation-derived HEOR ectopically expressing a wide range of gastric and intestinal markers. A.** Description of WT RFX6 gene, as well as both maternal and paternal allele of patient with compound-heterozygous mutation in the RFX6 gene. iPSC line of the RFX6 compound-heterozygous patient was generated at CCHMC Stem Cell and Pluripotent facility, as well as a CRISPR-corrected line, in which the paternal allele was corrected to a WT allele. **B.** Additional representative IF images of healthy (top) and RFX6 comp-het patient’s (bottom) esophageal biopsies of general epithelial marker (CDH1), esophageal marker (blue background- KRT5), gastric (orange background- PGA3, ATP4b), intestinal (green background- CDX2) and both (orange/green background- PDX1) markers. **C.** Additional representative IF images of CRISPR-corrected (top) comp-het (bottom) RFX6 iPSC-derived HEORs (bottom) of esophageal (blue background- KRT5, COL17A1), gastric (orange background- MUC6), intestinal (green background- CDX2) and gastric/intestinal (orange/green background- PDX1) markers. **D.** Relative transcript expression (normalized to PPIA) of additional gastric (PGC) and gastric/intestinal (PDX1) markers in RFX6 comp-het iPSC-derived HEOR, and control CRISPR-corrected iPSC-derived HEOR. All HEOR images are at 4 weeks ALI. Insets in B (CDH1, CDX2, PDX1) and C (MUC6) shows higher magnification views of the boxed areas. Scale bars: A- 100μm (PGA3, ATP4B, CTNNB1) and 50μm (CDH1, KRT5, CDX2, PDX1), C- 50μm, small insets- MUC6- 20μm. Data in D is presented as mean ± SEM. Statistical significance was assessed by Student’s T-test, $P<0.05$, ***$<0.001$, $N=3$.

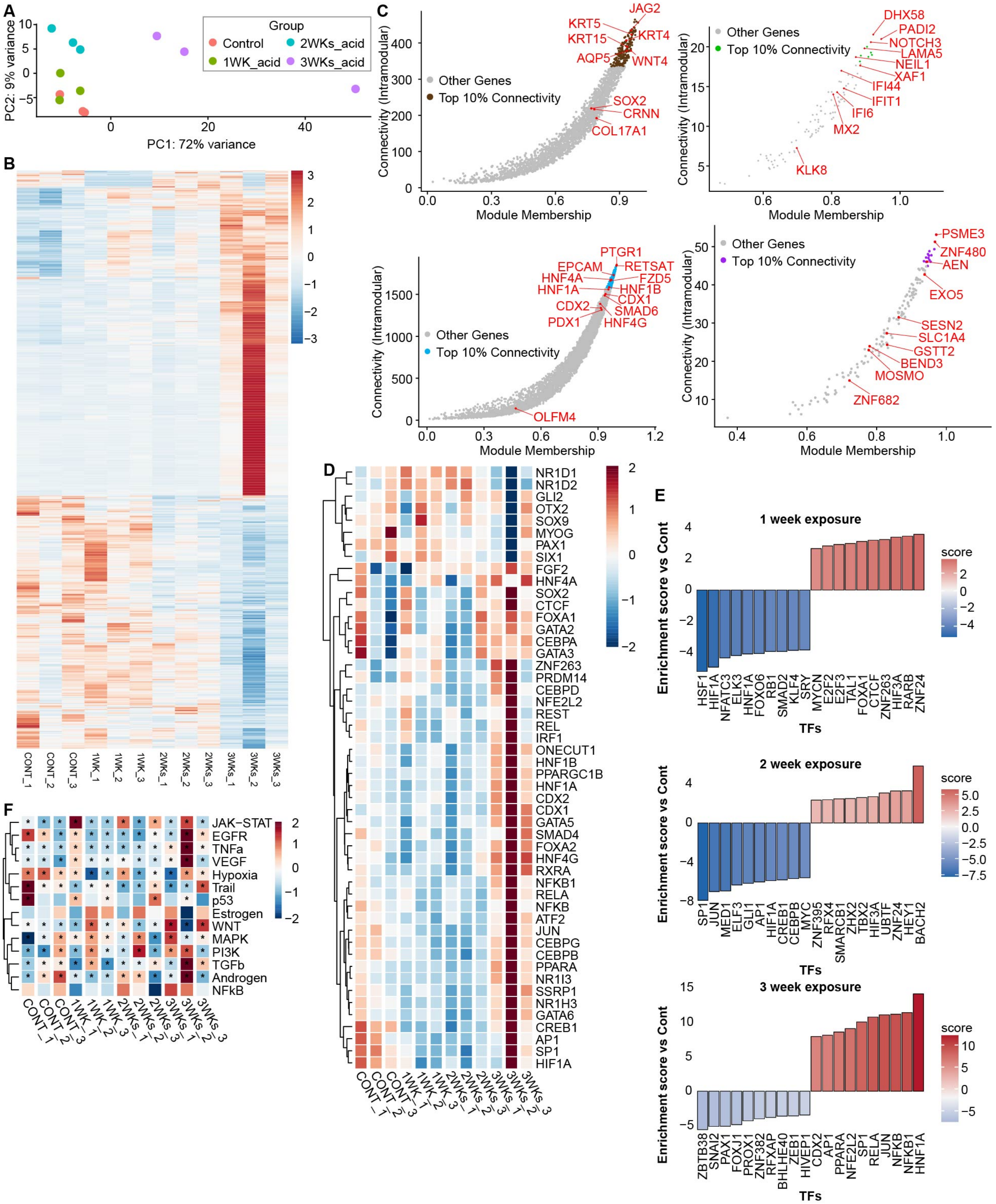



**Supplementary Figure 7. Bulk-RNA sequencing of chronically exposed HEOR cultures identifies early, temporally distinct molecular changes during induction and formation of BE.** **A.** Principal component analysis (PCA) of bulk transcriptional signature of control, 1-, 2-, and 3-weeks exposed HEORs. **B.** Heatmap of control, 1-week, 2-weeks and 3-weeks HEORs of all differentially expressed genes, in 3 biological replicates per condition. **C.** Module membership score vs connectivity score of members of the ME3 (brown), ME14 (green), ME1 (blue), and ME10 (purple) WGCNA modules. Top 10% connectivity represent “hub genes” likely to drive modules. **D.** Top 50 variably active TFs identified by decoupleR separated by sample. **E.** Top 10 up and downregulated TFs by activity at each timepoint of bile acid treatment relative to control. **F.** Heatmap showing relative activity of signaling pathways scored by decoupleR for each sample. * indicates statistical significance for multivariate model fit.
